# The hippocampal cognitive map of a natural environment

**DOI:** 10.64898/2026.12.10.771988

**Authors:** Can Liu, Jiaqi Shen, Wenbo Tang, Zifang Zhao, Maria Aurelio, Hongyu Chang, Ryan Harvey, Estrella Carbajal-Leon, Azahara Oliva, Antonio Fernandez-Ruiz

**Affiliations:** Department of Neurobiology and Behavior, Cornell University, Ithaca, NY, USA

## Abstract

Decades of hippocampal research have elucidated basic principles of spatial coding. Individual place cells encode discrete locations, and their population activity generates a low-dimensional cognitive map of the environment. However, these principles derive from studies conducted in laboratory settings that do not fully capture the sensory richness of outdoor natural environments. We conducted large-scale wireless hippocampal recordings in rats foraging in indoor and natural outdoor enclosures of matched dimensions. Outdoors, place cells formed more numerous, smaller fields, and population activity distinguished nearby locations more sharply. Hippocampal representations exhibited up to approximately threefold higher dimensionality outdoors, and this difference persisted after controlling for behavioral variation. Higher dimensionality was accompanied by stronger mixed selectivity in single neurons and with more diverse cell assembly dynamics. A firing-rate model reproduced differences in place cell properties and population dimensionality by varying the dimensionality, spatial correlation length and behavioral sampling of sensory inputs in the environment. These findings indicate that canonical principles of place cell coding and the structure of hippocampal cognitive maps significantly differ in natural environments, and provide a mechanistic explanation for how sensory input structure and its interaction with behavior could expand representational dimensionality.

## Introduction

Spatial navigation is a fundamental cognitive function across the animal kingdom. Laboratory studies, often involving rodents navigating mazes, have uncovered core principles of the brain’s spatial code^1–3^. In small arenas, hippocampal place cells typically exhibit single, discrete firing fields at specific locations, whereas in larger environments they develop multiple, broader fields^8–11^. At the population level, hippocampal activity often occupies a low-dimensional manifold whose topology reflects that of the environment^5–7,12–15^. Low-dimensional population representations are widespread across brain regions and behaviors^16–19^ and can support robust coding, pattern completion, efficient downstream readout and generalization across related experiences^20–22^. Higher-dimensional representations can instead increase information capacity, improve pattern separation and facilitate the linear readout of multiple variables^23–25^. The dimensionality of the hippocampal cognitive map may therefore reveal how the circuit balances robustness and generalization against coding capacity and flexibility ^20,26^.

In the wild, rodents navigate large, complex environments containing diverse, changing sensory cues ^27–29^. Natural settings also provide a far broader range of opportunities for action (or behavioral affordances) than traditional laboratory mazes, such that even apparently similar navigational behaviors may engage different computations. It remains unclear to what extent principles of hippocampal spatial coding derived from laboratory environments generalize to natural outdoor environments. One possibility is that canonical place cell features and population dynamics are largely preserved, suggesting that the hippocampus abstracts away sensory complexity to maintain a predominantly spatial, low-dimensional map. Alternatively, it might expand its representational space to integrate location with diverse sensory, behavioral and internally generated variables, enabling more flexible computations and better discrimination. Distinguishing between these possibilities requires comparing hippocampal place cell features and population structure during matched behaviors in laboratory and natural outdoor environments.

To address this question, we recorded large ensembles of hippocampal place cells as rats foraged in natural outdoor enclosures in a grassy meadow. To examine the influence of environmental context, we tracked the same neurons while animals performed the same random-foraging task in indoor and outdoor enclosures of identical dimensions (Fig. 1a and Supplementary Fig. S1). Outdoors, place cells formed more numerous and smaller fields than indoors, generating a finer-grained population map. Representational dimensionality was approximately three-fold higher outdoors, accompanied by greater neuronal mixed selectivity and more diverse temporal dynamics of cell assemblies. A computational model quantitatively reproduced key indoor–outdoor differences in place cell features and population dimensionality by varying sensory input structure and its behavioral sampling. These findings show that the place cell features and low-dimensional population organization characteristic of laboratory settings are not invariant properties of hippocampal spatial coding. Instead, the hippocampus expands its representational space in natural environments, revealing how environmental complexity can reshape the neural computations that support navigation.

**Figure 1.**
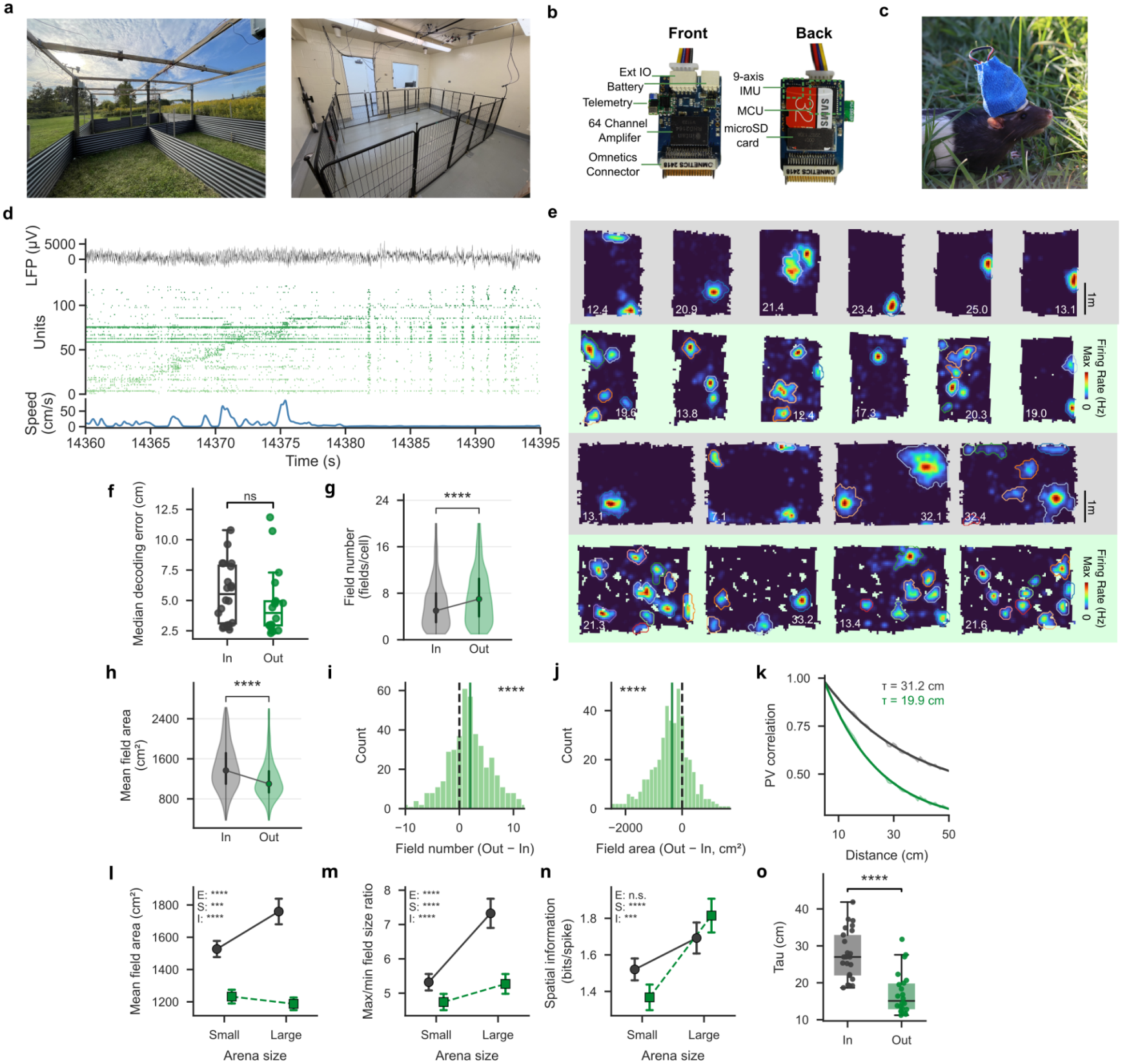
Large-scale recording of hippocampal place cells reveals distinct properties in an outdoor natural environment. **a)** Photographs of outdoor (left) and indoor (right) enclosures. **b)** Custom WILD datalogger^30^. Ext I/O, extension input/output; IMU, inertial measurement unit; MCU, microcontroller unit. **c)** Rat in the outdoor enclosure during recordings (implant covered with a blue protective wrap). **d)** Example of neural data from one recording session. Top trace, hippocampal local field potential (LFP). Middle, raster plot of spikes for all recorded units. Bottom, animal speed. **e)** Representative spatial firing rate maps for the same cells recorded in indoor (grey) and outdoor (green) small (top rows) and large (bottom) enclosures. Numbers indicate peak firing rates (Hz). **f)** Median Bayesian position decoding error in indoor and outdoor sessions (n = 19 indoor and 17 outdoor sessions in 5 rats, p = 0.145, Mann–Whitney U-test). **g)** Number of place fields per cell indoors versus outdoors for small and large enclosures combined (n = 1,336 and 999 cells, respectively, p = 1.54 × 10^− 11^, Mann–Whitney U test). **h)** Mean place field area for small and large enclosures combined (p = 5.62 × 10^−55^, Mann–Whitney U-test). **i)** Per-cell change in place field number (outdoors − indoors) for paired place cells (n = 439 cells, p = 2.72 × 10^−19^, sign test). **j)** Per-cell change in mean field size for paired place cells (n = 439, p = 4.35 × 10^− 29^, Wilcoxon signed-rank test). **k)** Population vector correlation as a function of spatial distance in a representative session pair. τ, spatial decay constant. **l)** Mean field area per place cell in indoor and outdoor small and large arenas (n = 835 / 501 / 569 / 430 cells for indoor-small, indoor-large, outdoor-small, outdoor-large enclosures, respectively. P = 6.40 × 10^−44^, 1.38 × 10^−4^, and 1.99 × 10^− 6^ for environment, arena size, and environment × arena size interaction, respectively, two-way ANOVA). **m)** Ratio of largest to smallest field size per cell, presented as in l (n = 750 / 459 / 529 / 411 cells in the same group order, with p = 9.76 × 10^− 15^, 4.35 × 10^−18^, and 1.60 × 10^−6^). **n)** Spatial information per place cell, presented as in l (p = 0.283, 4.85 × 10^−14^, and 3.95 × 10^−4^). **o)** Spatial decay time constant (tau) across indoor and outdoor sessions (n = 25 indoor and 22 outdoor sessions, p = 1.30 × 10^− 5^, Mann–Whitney U-test).

## Results

### Hippocampal place cells form more numerous, smaller fields outdoors and a finer-grained map

To record large-scale neural ensembles for several hours while minimizing device and battery weight, we developed a lightweight, energy-efficient, modular datalogger (WILD; Fig. 1b and Supplementary Fig. S1;^30^). In addition to enabling electrophysiological recording, WILD incorporates a 9-axis Inertial Movement Unit (IMU), an on-board camera and a microphone. We implanted rats with bilateral silicon probes in the dorsal hippocampus and conducted wireless recordings with WILD (Fig. 1c and Supplementary Fig. S1). We recorded up to more than one hundred hippocampal neurons simultaneously (Fig. 1d), tracking the same cells during consecutive indoor and outdoor random foraging sessions on the same day (n = 2,797 neurons in total; Fig. S2). In each session (∼1-2 hours), rats explored the enclosures to collect randomly scattered cereal crumbs. The order of indoor and outdoor sessions, conducted during daytime, varied across days, and each animal’s initial session in each enclosure was excluded from all analyses to minimize novelty effects.

We first compared hippocampal place cell features across environments. To ensure adequate spatial coverage, we divided the enclosures into smaller sections, with matched dimensions and shape indoors and outdoors: “small” (1.7 x 2.4 m) and “large” (3.4 x 2.4 m) (Fig. S1). We recorded large numbers of place cells in all enclosures (Fig. 1e and Supplementary Fig. S3). Their spatial rate maps were highly stable both indoors and outdoors (Supplementary Fig. S4a). Decoding error for the animal’s position did not differ significantly between indoor and outdoor conditions (Fig. 1f) and was similar to that reported in traditional laboratory mazes^15,31^.

Visual inspection of rate maps for the same cells across indoor and outdoor enclosures of matched dimensions revealed marked differences: place cells outdoors formed more fields than indoors, and these were generally smaller (Fig. 1e and Supplementary Fig. S2). Indeed, on average, place cells had significantly more fields per neuron (Fig. 1g), and those were smaller (Fig. 1h) outdoors than indoors. These differences were larger with pairwise comparison of the same neurons that had place fields in both environments. Most of these place cells expanded their field number (Fig. 1i) and contracted their field size (Fig. 1j) outdoors. In contrast, other place cell features remained largely unchanged across environments (Supplementary Fig. S3). The differences in field number and size across environments were not explained by behavioral variables (Supplementary Fig. S4) or by place cell definition criteria (Supplementary Fig. S5b). Furthermore, signal-to-noise ratio, unit isolation and quality metrics did not differ significantly between indoor and outdoor sessions, indicating that the increased field number outdoors was not due to noisier units (Supplementary Fig. S2d). As a stricter behavioral control, we restricted place cell analysis to straight trajectories with similar speed in both enclosures, ensuring behavior was thus matched across environments. The differences in place field number and size persisted under these conditions (Supplementary Fig. S4c–h).

We hypothesized that the greater heterogeneity of the outdoor enclosures might be associated with finer spatial differentiation in hippocampal maps. To test this, we calculated correlations between firing rate population vectors as a function of spatial distance. Hippocampal population activity decorrelated more rapidly with distance outdoors than indoors (Fig. 1k,l). Thus, nearby locations were represented by more distinct population activity patterns outdoors.

Next, we compared how place cell features changed with enclosure size. Indoors, mean place field size increased with enclosure size (Fig. 1m), consistent with previous observations^8–11^. This expansion was heterogeneous; individual place cells displayed a mixture of small and very large fields (Fig. 1e and Supplementary Fig. S2). The ratio of the largest to the smallest field size within individual neurons increased substantially from the small to the large indoor enclosure (Fig. 1n). In contrast, this heterogeneous place field expansion with enclosure size was not observed outdoors (Fig. 1e and Supplementary Fig. S2). Neither average place field size nor the ratio of the largest to the smallest field size per neuron changed significantly between the small and large outdoor enclosures (Fig. 1m,n). In addition, spatial information across place cells was similar between the small indoor and outdoor enclosures but significantly higher outdoors in the large enclosures (Fig. 1o). A similar difference in how spatial coding varied with enclosure size was observed using other metrics of spatial tuning (Supplementary Fig. S3). One plausible explanation is that the main sensory cues indoors are concentrated at enclosure boundaries, so their influence decreases with distance from those boundaries. Outdoors, sensory cues may remain informative farther from enclosure boundaries. In support of this interpretation, field size indoor, but not outdoors, increased with distance from enclosure boundaries (Supplementary Fig. S3). These results suggest that the mechanisms of scaling of the hippocampal cognitive map are qualitatively different in natural outdoor environments compared to indoor settings.

Together, these findings reveal more numerous, smaller place fields, finer spatial differentiation and distinct map scaling rules outdoors compared with indoors.

### High-dimensional representation of outdoor environments

To determine whether the geometry and dimensionality of hippocampal population representations differed between indoor and natural outdoor environments, we compared the activity of the same neurons across paired indoor and outdoor foraging sessions. Consistent with previous studies, we found a low-dimensional neural manifold indoors that closely matched the geometry of the enclosure (Fig. 2a,c and Supplementary Fig. S6). Outdoors, the hippocampal manifold appeared strikingly different, with a more complex shape with a weaker correspondence with the physical geometry of the enclosure (Fig. 2b,c). In both environments, however, population representations contained structured spatial information and differed significantly from a random distribution (shuffling spatial position labels; Fig. 2c). Whereas the indoor embedding approximated a two-dimensional sheet, the outdoor embedding was more volumetric (Fig. 2b and Supplementary Fig. S6), with greater thickness (Fig. 2d) and entropy (Fig. 2e). Differences across environments were replicated with a different manifold embedding method, and were consistent across animals and time within a session (Supplementary Fig. S6).

**Figure 2.**
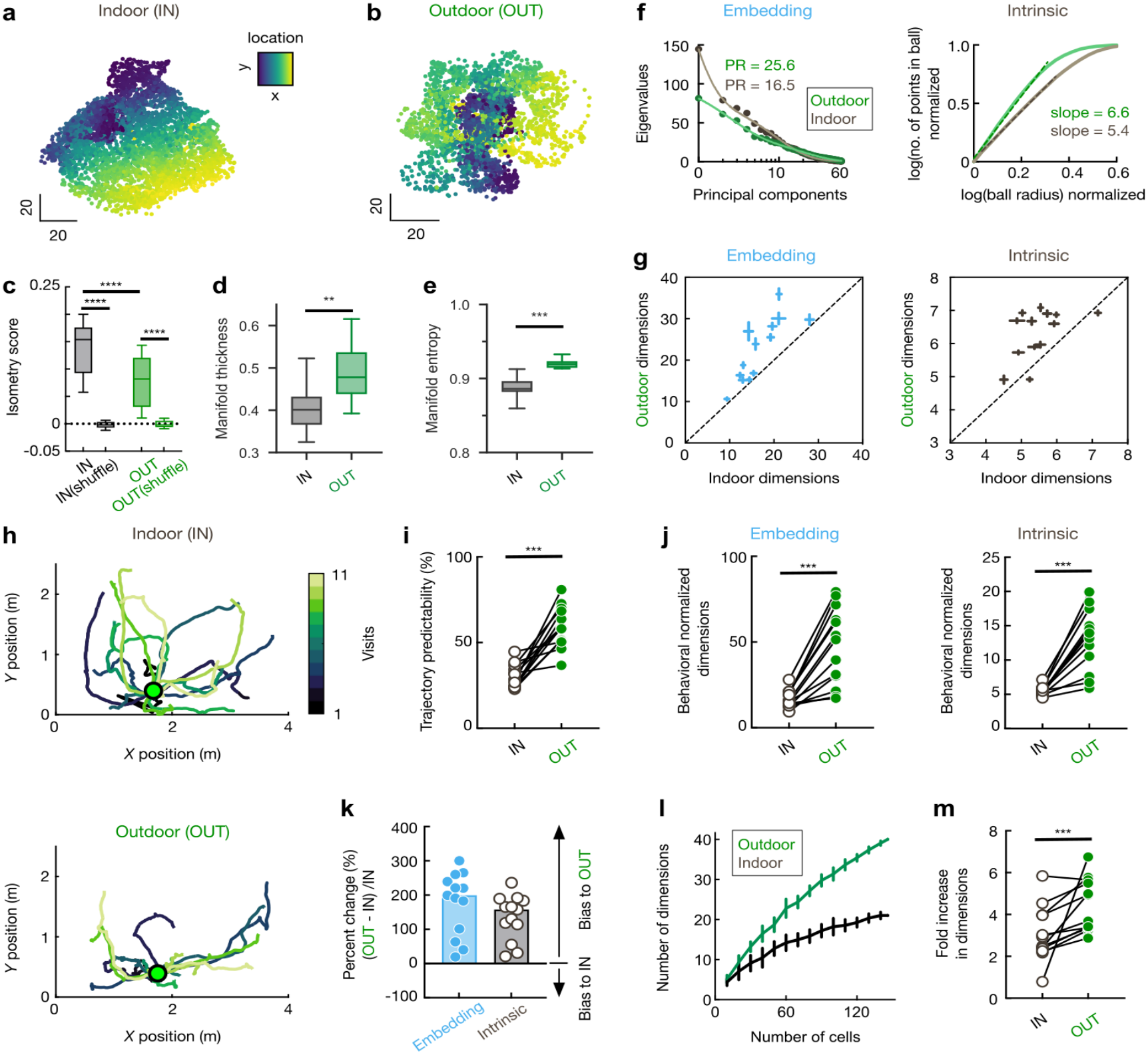
Higher-dimensional hippocampal population representations outdoors. **a**,**b)** Animal position projected onto a two-dimensional embedding of the hippocampal manifold in a representative indoor – outdoor session pair. Neural manifolds were inferred using unsupervised latent manifold tuning (LMT) during locomotion periods. **c)** Isometry score, defined as the correlation between pairwise distances in neural and physical spaces (*n* = 21 indoor and 20 outdoor sessions from 5 rats; *F*(3,78) = 70.44, \*\*\*\**p*(OUT vs. IN) = 1.31e-5, \*\*\*\**p*(OUT vs. OUT shuffle) = 7.50e-9, \*\*\*\**p*(IN vs. IN shuffle) < 1e-16, one-way ANOVA with Tukey’s post hoc). Shuffle: shuffling spatial position labels. **d**) Manifold thickness in indoor (IN) and outdoor (OUT) sessions (n = 13 session pairs from 5 rats; **p = 0.0017, two-sided Wilcoxon signed-rank test). **e**) Persistent entropy of the population manifold (n =13; ***p = 2.4 × 10^−4^), indicating increased topological complexity outdoors. Boxes show median and interquartile range; whiskers show the full range. **f)** Embedding (*left*) and intrinsic (*right*) dimensionality of population representations for a representative indoor-outdoor session pair. PR = participation ratio. **g)** Embedding (*left*) and intrinsic (*right*) dimensionality across all indoor-outdoor session pairs (*n* = 13 pairs from 5 rats). Error bars indicate the standard error estimated by bootstrapping. **h)** Behavioral trajectories for an example indoor-outdoor session pair, showing repeated visits (*n* = 11) to the same spatial location (green circle). Note that indoor trajectories exhibit greater variability in approach and departure compared to outdoors. **i)** Trajectory predictability was significantly higher outdoors (\*\*\**p* = 0.00024, Wilcoxon paired test; *n* = 13 session pairs from 5 rats). **j)** Embedding (*left*) and intrinsic (*right*) dimensionality after matching trajectory predictability across spatial states between indoor and outdoor sessions (***both *p’s* = 0.00024, Wilcoxon paired test; *n* = 13 session pairs from 5 rats). **k)** Percent change in embedding and intrinsic dimensionality (*n* = 13 session pairs from 5 rats). **l)** Number of dimensions as a function of the number of neurons sampled in a representative indoor - outdoor session pair. **m)** Dimensionality increased faster outdoors by increasing the size of the neural population sampled across all indoor - outdoor session pairs (\*\*\**p* = 0.001, Wilcoxon paired test; *n* = 12 session pairs from 4 rats).

To quantify the dimensionality of hippocampal population representations, we used two complementary measures: embedding dimensionality (the number of principal components contributing substantially to population variance) and intrinsic dimensionality (estimated using the manifold correlation dimension). Both measures were significantly higher outdoors, by up to a factor of two (Fig. 2f,g).

The increase in neural dimensionality outdoors could not be attributed to differences in neuronal sampling (as the same neurons were compared), enclosure dimensions or explicit task demands, which were matched across environments. Control analysis further indicated that the reported differences in population geometry and dimensionality were not explained by the measured behavioral variables, including speed, exploration time and spatial occupancy (Supplementary Fig. S6).

All analyses were restricted to periods of active exploration, excluding pauses, and other behaviors such as grooming or rearing. Nevertheless, differences in movement trajectories could influence dimensionality comparisons by constraining the range of states sampled by the neural population. In contrast to the higher neural dimensionality outdoors, visual inspection suggested greater variability in animals’ spatial trajectories indoors (Fig. 2h). To characterize the structure of navigation trajectories, we quantified trajectory predictability, the likelihood of correctly predicting the next spatial location from the current location. Predictability was consistently higher outdoors (Fig. 2i), indicating more stereotyped navigation patterns. This difference was stable over time and across animals and was replicated with an alternative method (Supplementary Fig. S6). Moreover, measuring behavioral dimensionality during navigation epochs revealed that it was also lower indoors (Supplementary Fig. S6). After accounting for this difference in trajectory structure, the indoor–outdoor difference in neural dimensionality was even larger (Fig. 2j and Supplementary Fig. S6j–k), reaching approximately threefold (Fig. 2k).

As an alternative behavioral control, we restricted these analyses to straight trajectories with similar speed in both enclosures. The higher dimensionality outdoors persisted under these conditions (Supplementary Fig. S6).

Because measured dimensionality is constrained by the number of sampled neurons, it generally increases with population size and approaches an asymptote once the dominant shared activity patterns are sufficiently sampled^32^. To compare this dependence across environments, we estimated dimensionality after subsampling the recorded neurons. In both environments, dimensionality increased with neural population size (Fig. 2l-m). Indoors, it quickly approached asymptote, indicating that population activity was dominated by a limited set of modes. Outdoors, dimensionality continued to increase throughout the sampled population range, suggesting that the natural environment engaged more independent representational variables or their combinations to generate an expanded representational space.

To assess whether unstructured noise could explain the higher neural dimensionality outdoors, we applied shared variance component analysis (SVCA2^33^). SVCA2 estimates the population covariance spectrum from activity shared between non-overlapping subsets of neurons, reducing contributions from independent neuronal noise, including stochastic spiking variability. Dimensionality estimated from this spectrum remained higher outdoors than indoors (Supplementary Fig. S6), supporting higher-dimensional shared population structure and arguing against independent noise as the explanation for the observed differences.

Together, these analyses show that hippocampal population representations have more complex geometry and higher dimensionality outdoors, with an approximately threefold difference after accounting for spatial trajectory structure (Fig. 2k).

### Enhanced mixed selectivity contributes to higher dimensionality outdoors

We next asked which factors might contribute to the differences in place cell features and population dimensionality between indoor and outdoor environments. Because locomotor speed and head pose influence environmental sampling ^34–36^, we analyzed their influence on hippocampal neuron firing. We estimated these variables using a custom model integrating IMU and video features (Fig 3a). We found significant neuronal tuning to head pose and locomotor speed in both environments. Tuning curves for the same neurons showed consistently stronger modulation outdoors (Fig. 3b). Across the population, modulation by head pose and speed was stronger outdoors, whereas modulation by position was weaker (Fig. 3c–e).

**Figure 3.**
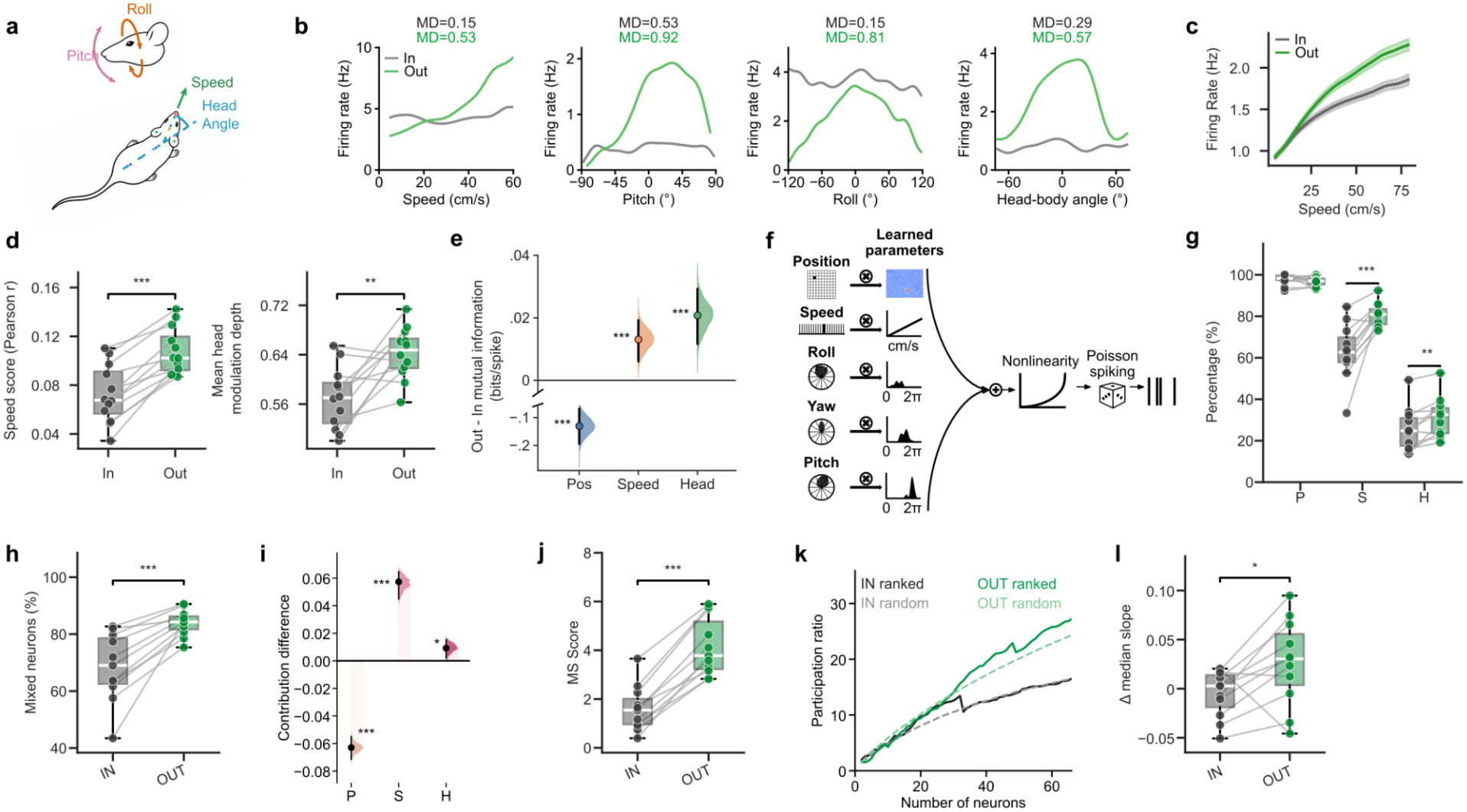
Greater mixed selectivity for position, speed and head pose outdoors. **a)** Schematic of the behavioral variables: locomotor speed, head pitch and roll, and head–body angle. **b)** Firing-rate tuning curves for speed, pitch, roll and head–body angle in four representative pyramidal neurons, indoors (gray) and outdoors (green). Modulation depth (MD) is indicated for each condition. **c)** Population-averaged firing rate as a function of running speed across neurons (mean ± SEM; n = 1,076 indoor and 1,131 outdoor neurons, from 12 paired sessions in 4 rats). **d)** Per-session mean speed score (Pearson’s r; left) and head modulation depth (mean of roll, pitch and head–body; right). n = 12 paired sessions from 4 rats; p = 0.00049 and 0.0068, respectively; two-sided Wilcoxon signed-rank tests. **e)** Mean outdoor − indoor differences in information per spike for position, speed and head pose. Dots indicate meas; bars, 95% BCa confidence intervals; filled curves, bootstrap distributions (DABEST). n = 1,024 indoor and 1,073 outdoor neurons from 4 rats; all p < 0.001, two-sided unpaired permutation tests. **f)** Schematic of the Poisson GLM used for neural encoding. **g)** Percentage of cells significantly tuned by position (P), speed (S), and head pose (H) variables (n = 11 paired sessions from 4 rats; P: p = 0.208; S: p= 5.65 × 10^−4^; H: p = 4.19 × 10^−3^, paired t-tests). **h)** Percentage of neurons significantly tuned to multiple behavioral variables. (n = 11 paired sessions; p = 3.37 × 10^−4^, paired t-test) **i)** Outdoor − indoor differences in relative log-likelihood improvement (RLLHI) for position, speed, and head pose. P: p = 2.74 × 10^−72^; S: p = 2.96 × 10^−59^; H: p = 0.0116; two-sided paired Wilcoxon signed-rank tests. **j)** Mean mixed selectivity (MS) score across matched session pairs (n = 11; p = 1.84×10^− 7^, paired t-tests). **k)**, Example session showing increase in the number of dimensions as neurons are added sequentially. Neurons were added either in descending order of MS score or in random order. **l)** Difference in the median slope of the dimensionality curve between MS score–ranked and random orderings (as in (k); Δ median slope; random: median of 1,000 orderings; n = 11 paired sessions from 4 rats; p = 0.042, two-sided paired Wilcoxon signed-rank test).

To quantify the contribution of each variable to neuronal firing in an unbiased manner, we fitted nested linear-nonlinear-Poisson models to each cell’s spike train and assessed their respective contribution in held-out data^37,20^ (Fig. 3f). A larger fraction of neurons was significantly modulated by speed and head pose outdoors (Fig. 3g), and most were modulated by more than one variable, indicating mixed selectivity (Fig. 3h;^23,37,20^). Furthermore, position contributed more to predicting neuron firing indoors, whereas speed and head pose outdoors (Fig. 3i). Overall, the degree of mixed selectivity increased significantly outdoors (Fig. 3j), consistent with a greater contribution of behavior-dependent sensory sampling on hippocampal activity. These differences were not explained by the distributions of speed or head pose across environments (Supplementary Fig. S7).

To relate population dimensionality to single-neuron mixed selectivity, we analyzed how dimensionality increased as neurons were added sequentially, either in descending order of mixed-selectivity score (MS) or in random order. Dimensionality increased significantly faster when high-MS neurons were added first (Fig. 3k,l). This dimensionality gain was significantly larger outdoors than indoors (Fig. 3k,l). These results suggest that enhanced mixed selectivity contributes to the higher-dimensional population representation outdoors.

### More diverse cell assembly dynamics during outdoor navigation

We next asked whether higher dimensionality outdoors was accompanied by differences in the temporal organization of population activity. Hippocampal computations are supported by the coactivity of cell assemblies, groups of neurons that fire together on millisecond timescales^38–40^. We hypothesized that assembly activation during navigation would be more diverse outdoors, reflecting more diverse hippocampal computations afforded by the richer natural environment.

We quantified assembly dynamics during active locomotion in two ways: the identity of assemblies active within each theta cycle and their relative activation strengths (Fig. 4a and Supplementary Fig. S8a–b). Outdoors, combinations of active assemblies were more diverse across theta cycles (Fig. 4b,c), yielding a distribution of assembly patterns with higher entropy than indoors (Fig. 4d). In addition, indoors, activity within theta cycles was dominated by a few strong assemblies, whereas outdoors it was distributed more evenly across assemblies (Fig. 4e). The overall distribution of assembly activation strengths was also more even outdoors, indicating that more assemblies strongly contributed to population activity variance (Fig. 4f,g). Together, these results indicate greater diversity in both the combinations and relative strengths of assembly activation outdoors.

**Figure 4.**
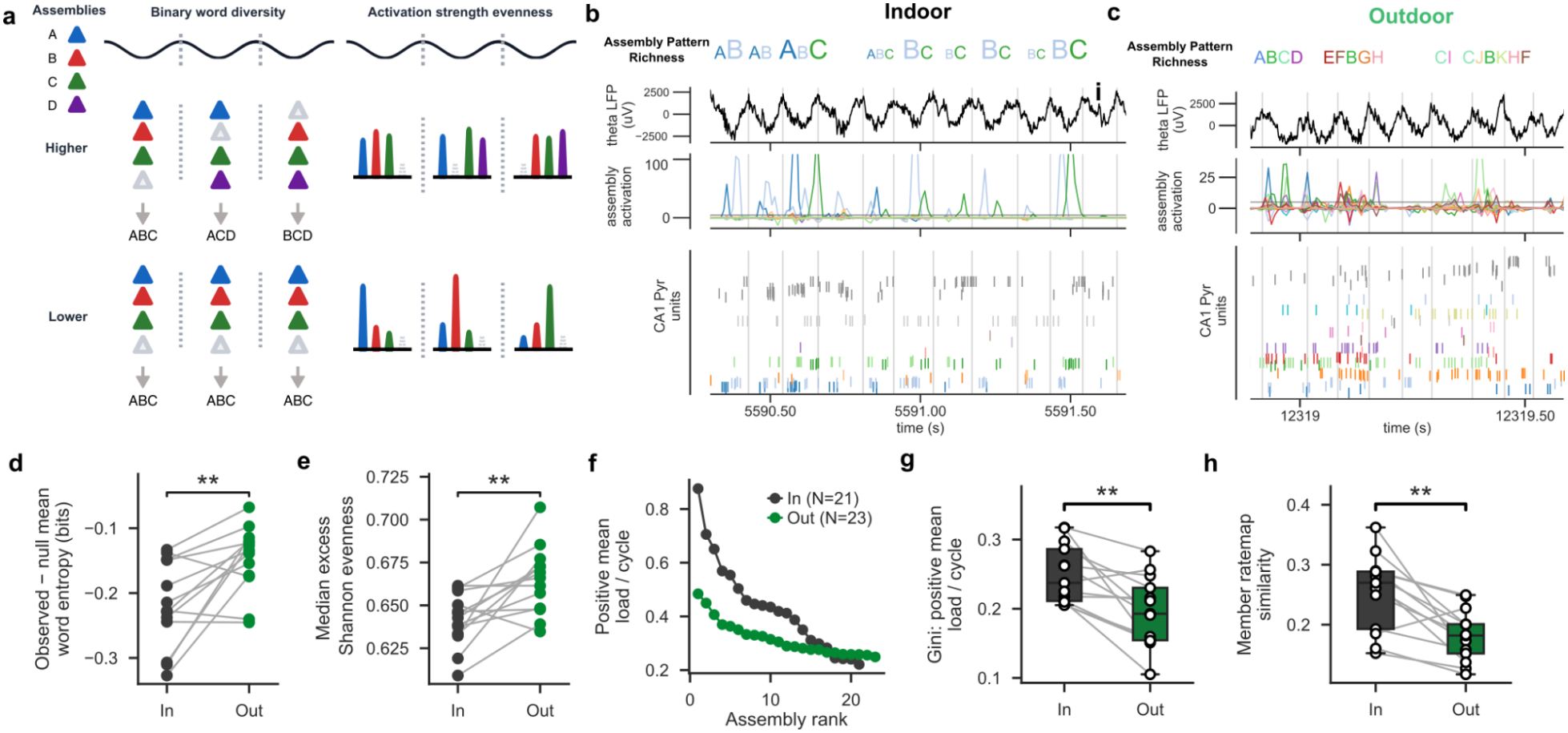
More diverse hippocampal assembly dynamics outdoors. **a)** Schematic of assembly-pattern diversity across theta cycles. Binary word diversity captures changes in active assembly identity across cycles, whereas activation-strength evenness captures how evenly activity is distributed among active assemblies. Colored symbols indicate active assemblies; gray symbols indicate inactive assemblies. **b, c)** Representative indoor **(b)** and outdoor **(c)** examples of assembly activity during exploration. Top: hippocampal LFP; middle: assembly activation strength; bottom: CA1 pyramidal cell spiking raster. Colored traces and raster ticks indicate units belonging to different assemblies; gray ticks indicate other pyramidal units. Colored letter annotations above selected theta cycles mark the active assembly identity, with letter size indicating relative activation strength. Outdoor assembly combinations (words) were more diverse and their activation strengths were more evenly distributed. **d)** Observed word entropy minus mean shuffled word entropy (bits), with assembly counts matched within each day (n = 13 paired indoor–outdoor sessions from 5 rats; p = 0.0046, two-sided Wilcoxon signed-rank test). **e)** Higher excess Shannon evenness (a measure of how evenly activation strength is distributed) of assembly strength across theta cycles outdoors than indoors (n = 13 paired sessions; p = 0.0034, two-sided Wilcoxon signed-rank test). **f)** Ranked assembly activation strength in an example recording pair. **g)** Activation-strength Gini coefficient, showing greater concentration indoors (n = 13 pairs; p = 0.0017). **h)** Similarity of assembly members’ firing rate maps, summarized as the median pairwise Pearson correlation within each assembly and then across assemblies per recording day. Lines connect matched indoor–outdoor observations (n = 13 paired sessions; two-sided Wilcoxon signed-rank test, W = 5, P = 0.0024).

To examine how assembly activity relates to spatial tuning, we measured correlations between the firing-rate maps of assembly members. These correlations were higher indoors than outdoors (Fig. 4h), suggesting that assembly activation outdoors was more driven by additional variables.

### Sensory input structure and behavioral modulation account for place cell and dimensionality differences across environments

We hypothesized that sensory inputs differ between the indoor and outdoor enclosures in two key aspects. First, outdoor sensory inputs are more diverse and therefore have a higher dimensionality. Second, sensory inputs change over shorter distances as rodents navigate through grass, resulting in a shorter spatial correlation length. This finer spatial structure reflects localized olfactory, somatosensory, and visual cues from the vegetation and soil, whereas indoor sensory cues vary more gradually over space. To add additional support for this interpretation, we analyzed videos recorded with WILD’s head-mounted camera while rats foraged in the enclosures (Fig. 5a-b and Supplementary Fig. S1). We found that the recorded videos had shorter spatial correlation length (Fig. 5c) and higher effective dimensionality outdoors (Fig. 5d).

**Figure 5.**
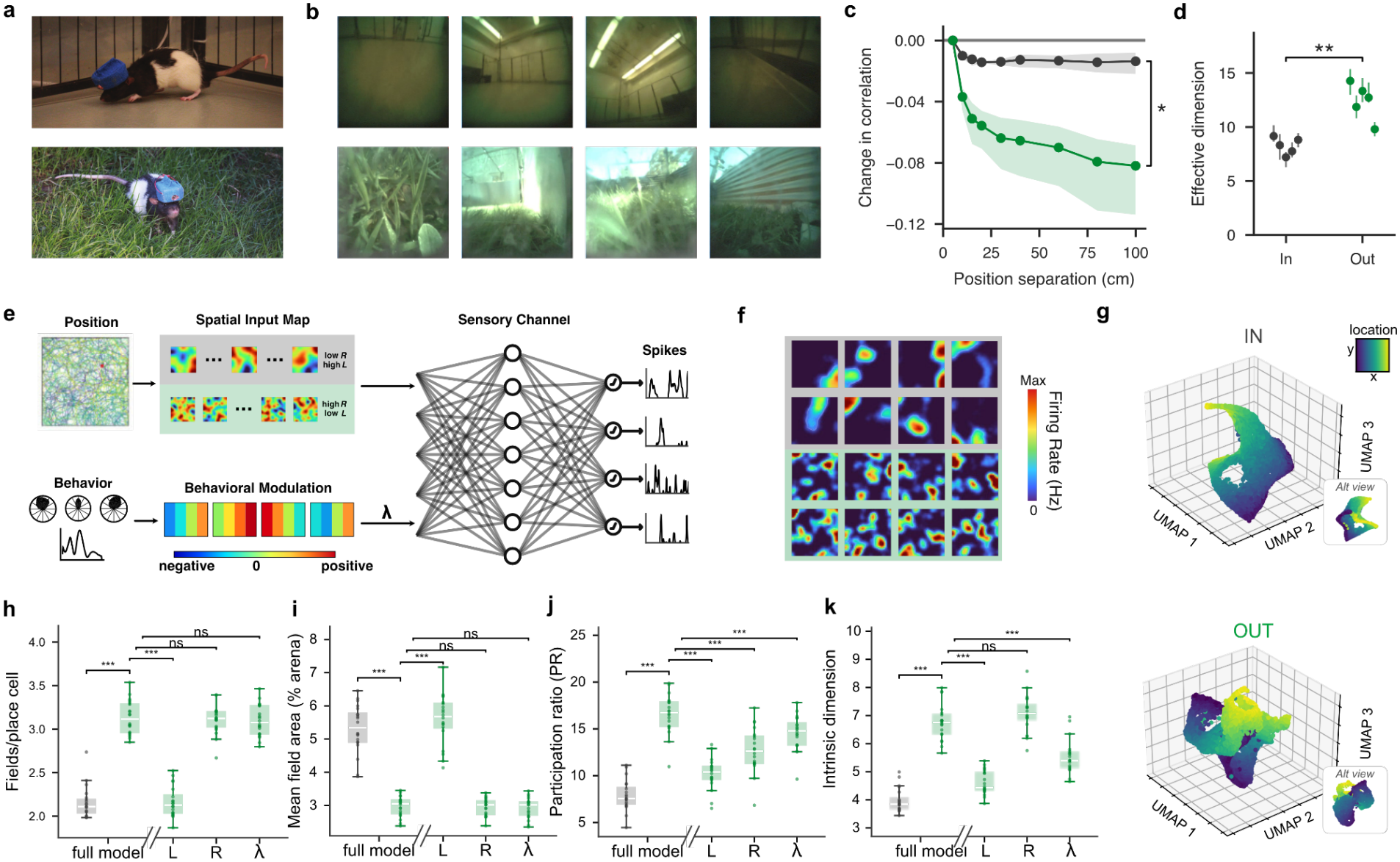
Spatial and behavioral mechanisms shape neural population organization. **a)** Example images with rats wearing WILD head-mounted cameras. **b)** Video frames recorded with head-mounted camera during indoor (top) and outdoor (bottom) foraging. **c)** Change in image similarity (Pearson correlation) as a function of distance traveled (mean ±95% animal-bootstrap CI) dropped faster outdoors (n = 5 sessions per environment in 4 rats, *p* < 0.05, bout bootstrap, Holm-corrected). **d)** Effective dimension (session median, 10th–90th percentile) was higher outdoors (*p* = 0.008, exact permutation). **e)** Model schematic. **f)** Representative spatial firing-rate maps for model neurons in indoor and outdoor environments. **g)** Three-dimensional UMAP embeddings of population activity derived from simulated spike trains in both environments. Each point represents a simulated population activity state. **h-k**, Model outputs and ablations of individual factors isolating the contributions of spatial input correlation length (L), sensory input rank (R) and interactions between position and behavior (λ). Ablations independently matched outdoor L, R, or λ to its indoor value within each realization. Within each panel, p values are listed first for the indoor versus outdoor comparison in the full model, followed by comparisons of the full outdoor model with outdoor controls matched for L, R, and λ, respectively (n = 20 paired simulation realizations; two-sided paired t-tests for all comparisons). *** p < 0.001; ns, not significant (p ≥ 0.05 or absolute change < 5% of the full-model mean). **h)** Mean number of fields per place cell (p = 2.40 × 10^− 12^, 1.03 × 10^−13^, 5.52 × 10^−1^, and 4.11 × 10^−5^). **i)** Mean place-field area (% arena), averaged across all accepted fields within each realization (p = 4.66 × 10^−11^, 8.27 × 10^−13^, 6.90 × 10^−1^, and 1.42 × 10^−7^ ). **j)** Participation ratio (PR; p = 9.37 × 10^−12^, 1.38 × 10^−11^, 3.92 × 10^−6^, and 7.89 × 10^−14^). **k)** Intrinsic dimension estimated using the correlation-dimension method (median of 10 subsampling-based fits; p = 7.51 × 10^−12^, 3.03 × 10^−13^, 9.80 × 10^− 3^, and 2.73 × 10^− 13^).

We constructed a computational model to test whether differences in sensory input structure and its modulation by locomotor speed and head pose could account for the observed differences in place cell features and population dimensionality.

We simulated random exploration of a square enclosure to generate position, speed and head pose over time (Fig. 5e). Three parameters varied between environments. The dimensionality of sensory inputs (R) was higher “outdoors” than “indoors”, while their spatial correlation length (how much they vary with distance; L) was lower. Environmental sensory features were sampled along the simulated trajectories and modulated by speed and head pose. Guided by our experimental observations (Fig. 3), this behavioral modulation (λ) was stronger outdoors. The resulting inputs were combined across sensory channels and projected through output weights to generate firing rates in a threshold-linear hippocampal population. This feedforward architecture held the numbers of sensory channels, output weights and hippocampal neurons constant across environments.

Spatial firing-rate maps from model neurons reproduced our experimental observations, with smaller and more numerous place fields outdoors (Fig. 5f), and a more complex and volumetric manifold geometry (Fig. 5g). To assess the contribution of each of the three parameters that differentiated indoor and outdoor conditions, we independently matched each parameter between environments and compared the resulting simulations with the full model. Matching spatial correlation length eliminated the indoor–outdoor differences in place field size and number, whereas matching input rank or behavioral modulation did not significantly alter these differences (Fig. 5h,i).

We next examined the dimensionality of the simulated population activity. Consistent with our experimental results, both embedding (Fig. 5j) and estimated intrinsic (Fig. 5k) dimensionality were higher outdoors. All three parameters, spatial correlation length, input diversity and behavioral modulation, contributed to the difference in embedding dimensionality (Fig. 5j). Spatial correlation length and behavioral modulation, but not input diversity, contributed to the difference in estimated intrinsic dimensionality (Fig. 5k).

Thus, varying three model parameters was sufficient to reproduce several key differences between indoor and outdoor hippocampal representations. Shorter sensory input spatial correlation lengths accounted for the smaller and more numerous place fields. Spatial correlation length and behavioral modulation jointly contributed to the higher estimated intrinsic dimensionality, while input diversity additionally contributed to the higher embedding dimensionality. These results suggest that, more than the diversity of sensory inputs at each location, how rapidly they vary over space and how their behavioral sampling influences neural responses are the main drivers for the observed differences in place cells and dimensionality.

## Discussion

We compared single-cell tuning, cell assembly dynamics, and population representational structure in large hippocampal ensembles recorded in indoor and natural outdoor enclosures. Recording the same neuronal populations enabled us to examine how canonical properties of the hippocampal cognitive map extend to a natural setting that more closely resembles rodents’ habitats in the wild.

Individual neurons exhibited more and smaller place fields outdoors, had stronger mixed selectivity for spatial and behavioral variables, and organized into assemblies with more heterogeneous temporal dynamics. Their collective activity also occupied a higher-dimensional representational space. These differences emerged during the same foraging task in enclosures of matched dimensions, persisted after controlling for measured behavioral differences and were not explained by unstructured noise. A computational model reproduced the observed differences in place-cell properties and population dimensionality by varying three features of sensory inputs: their effective rank, spatial correlation length, and sampling by behavior. Together, these results suggest that the hippocampal map adapts its spatial resolution and representational dimensionality to support the computations and behaviors afforded by each environment.

We hypothesized that sensory inputs have a shorter spatial correlation length outdoors, where nearby locations can differ substantially in visual, somatosensory, and olfactory cues associated with the grass and soil. In contrast, salient sensory cues indoors were concentrated at the enclosure boundaries. Consistent with this hypothesis, hippocampal population activity distinguished nearby locations more accurately outdoors. In the model, input correlation length was the main determinant of differences in place-field properties. This principle may also account for the different scaling of place fields with environment size. Previous studies reported larger place fields in larger laboratory environments^8^, particularly far for the boundaries^11^, and suggested that the combination of small and large place fields in the same cells constitutes an efficient code for large environments^10^. In our outdoor enclosures, however, place fields showed limited expansion with enclosure size while their spatial information increased. This difference is consistent with a greater availability of local sensory cues. Previous work has also shown how the availability of local cues in a maze impacts hippocampal place cell features^41,42^. How hippocampal maps scale to the much larger and more complex habitats occupied by wild rodents remains an open question.

We found a substantial increase in both embedding and intrinsic population dimensionality outdoors, suggesting that navigation in a natural environment expands the representational space expressed by hippocampal population activity. These measures capture distinct properties: narrower spatial tuning can increase embedding dimensionality without increasing the intrinsic dimensionality of a smooth representation determined solely by position^43^. The additional increase in estimated intrinsic dimensionality, together with stronger mixed selectivity, is consistent with population states varying along behavioral or other nonspatial dimensions as well as position. We hypothesize that, rather than relying on primarily spatial representations, the hippocampus generates multimodal maps that combine spatial and non-spatial information according to their behavioral relevance, a code that becomes more prominent in natural environments than in sensory impoverished laboratory mazes. This is consistent with the now well-established observation that hippocampal cells encode multiple other variables beyond space^44–49,20^.

Despite this expansion, outdoor population activity remained low-dimensional relative to the number of recorded neurons. The additional representational dimensions could nevertheless help distinguish events encountered at the same location. Higher-dimensional hippocampal outputs would enable downstream circuits a more efficient discrimination of multiple events in the same environment, increasing memory capacity and enabling more flexible computation to accommodate the complexity of natural environments. This interpretation is in agreement with previous proposals showing that diverse mixed selectivity can expand representational dimensionality and facilitate discrimination by downstream circuits^23,50^. Future studies should examine how connected regions read out these representations and support the expanded behavioral repertoire afforded by natural environments.

In contrast to the higher dimensionality of hippocampal representations, the dimensionality of navigation behavior was lower outdoors. Rats followed more stereotyped trajectories outdoors, possibly reflecting the repeated use of efficient routes through patchy vegetation and differences in foraging strategy. Consistent with this possibility, rodents in the wild create trails through vegetation and use them to efficiently navigate between shelters or food sources^27,51^. Our analyses were restricted to locomotion during foraging, excluding other types of behaviors rats displayed in the enclosures, and without explicit task-defined goals, social interactions or threats. The organization of hippocampal activity across the broader behavioral repertoire expressed in natural environments therefore remains to be determined.

A limitation of our study is that we sampled only one type of natural environment, whereas rodent habitats vary widely in the type, density and spatial correlation of cues available for navigation. Natural habitats also differ in the behaviors they afford. For example, our grassy meadow provides opportunities to interact with vegetation and dig in soil that are limited on paved urban surfaces. Therefore, hippocampal representations may vary across natural habitats according to both sensory input structure and behavioral affordances. Recreating key features of natural habitats in controlled indoor settings could help identify the conditions sufficient to reproduce the coding differences observed in this study.

Overall, this study highlights the importance of studying neural representations in natural environments. More numerous, smaller place fields coexist outdoors with sharper spatial discrimination and stronger mixed selectivity, suggesting an expansion of the cognitive map rather than a loss of spatial organization. More broadly, these findings suggest that hippocampal cognitive maps support flexible behavior by integrating multimodal information according to its behavioral relevance and adapting their spatial resolution and representational dimensionality to the availability and structure of sensory inputs, together with internal variables, including goals, prior experiences, and plans.

## Methods

### Animals

All experiments conformed to guidelines established by the National Institutes of Health and have been approved by Cornell University’s Institutional Animal Care and Use Committee. Rats (adult male Long-Evans, 350-550 g, 3-6 months old) were kept in the vivarium on a 12-hour light/dark cycle. Temperature and humidity in the room were kept at 68-72 F and 40-60%, respectively. They were housed 2 per cage before surgery and individually after it.

### Surgical procedures

Silicon probes (NeuroNexus and Cambridge NeuroTech) were mounted on micro-drives (Cambridge NeuroTech) to allow precise adjustment of the vertical position of sites after implantation. The probes were inserted above the target region. Craniotomies were sealed with dura gel. Two stainless steel screws were placed bilaterally over the cerebellum and over the frontal areas to serve as ground and reference electrodes. Several additional screws were driven into the skull and covered with dental cement to strengthen the implant. Finally, a 3D-printed resin base was attached to the skull with dental cement and connected to the ground screw to act as a Faraday cage, and the connectors were secured in the interior of a custom designed hat enclosure. After post-surgery recovery, probes were moved gradually in 50 to 150 µm steps per day until the desired position was reached. Hippocampal layers were identified physiologically by unit activity and characteristic LFP patterns^52–54,40^. A variety of different silicon probes were implanted targeting dorsal hippocampal CA1 bilaterally (-4.0 mm antero-posterior from Bregma, AP; ± 2.6 mm from midline, ML).

### Experimental enclosures

Recordings were conducted at Cornell University’s Liddell Field Station. A paddock (∼9.76 x 13.4 m) was constructed in a grassy meadow with wild vegetation using metal walls and wooden posts dug ∼0.3 m into the soil (Fig. 1a). Additional posts formed a frame around the paddock allowing to affix cameras and other hardware. Bird netting covered the top and sides, and grass was maintained at approximately 10 cm. Computers and other control equipment were located in a barn next to the paddock, where experimenters remained during recordings. Recording enclosures were created by dividing the paddock with polycarbonate panels. Large recording enclosures measured 2.44 × 3.35 m; small recording enclosures were half this area (1.67 × 2.44 m). An indoor enclosure was constructed in a room inside a building next to the outdoor paddock. Metal fences enclosed one large recording area of the same dimensions as the large outdoor enclosures, which was halved with an additional barrier panel to create smaller enclosures. Indoor fences were approximately 1 m high and lined with transparent acrylic; lighting was constant, and the flat, coated floor was cleaned with Peroxigard wipes between sessions. Control hardware was located in an anteroom separated from the recording area, where experimenters remained during the experiments. Experiments ran from May to November; outdoor sessions occurred only during daylight without rain.

### Behavior tracking

Behavior was recorded using multiple Basler cameras mounted on top of each enclosure at 30– 50 Hz with Pylon software. Outdoor cameras were housed in custom weatherproof enclosures. Cameras were hardware-triggered, and recorded camera TTL pulses synchronized video with electrophysiology. Animal positions were extracted using DeepLabCut and custom software.

### Open field foraging

Before surgery, animals were handled and habituated to foraging for scattered cereal pieces (Froot Loops) in a laboratory room. After full surgical recovery, animals were food-restricted to approximately 90% of unrestricted-feeding baseline weight, with water freely available, and transferred to the field station. Animals completed one or two 1–1.5-h sessions per day, indoors and/or outdoors. Recording session order and assignment to morning or evening were randomized. The first exposure to each environment was excluded to reduce novelty effects. Several times during a session, the experimenter tossed cereal pieces semi randomly into the arena, remaining away from the enclosure and out of the animal’s sight otherwise. Between sessions, they rested in their home cages on a quiet holding rack while sleep was recorded.

### Head orientation acquisition and calibration

Three-axis accelerometer, gyroscope and magnetometer signals were recorded at 1,250 Hz and resampled to 100 Hz using polyphase resampling with anti-aliasing filtering. Accelerometer and magnetometer values were clipped to the 0.1st–99.9th percentile range on each axis. After conversion to physical units, accelerometer signals were rescaled so that the median acceleration magnitude equaled 9.81 m/s^2^, and gyroscope offsets were corrected by subtracting each axis’s session median. Magnetometer measurements underwent ellipsoid calibration, with covariance-based whitening used when ellipsoid fitting failed, followed by a fourth-order, zero-phase Butterworth low-pass filter at 2 Hz.

Head orientation was estimated using a quaternion-based extended Kalman filter in a North– East–Down reference frame. Gyroscope measurements provided orientation predictions, while normalized accelerometer and magnetometer measurements provided corrections relative to gravity and the local magnetic field. Magnetometer influence was adjusted according to angular speed, acceleration magnitude, magnetic-field magnitude and disagreement between measured and predicted magnetic-field directions. The magnetometer weight decreased with a time constant of 0.1 s when reliability declined and recovered with a time constant of 2 s. Observations failing the reliability criteria were excluded from the magnetic correction. Estimated orientations were corrected for sensor mounting and converted to roll, yaw and pitch in radians using the ZYX Euler-angle convention. Angular traces were unwrapped, with additional offset corrections applied to detected changes exceeding 300° within 0.5 s. Accelerometer measurements were transformed into world coordinates using the estimated orientation. The session median was subtracted from each component to obtain baseline-corrected acceleration in m/s^2^.

Velocity components were estimated by cumulative integration with a 0.01-s time step and high-pass filtered using a second-order, zero-phase Butterworth filter at 0.1 Hz to suppress integration drift. All calculations were performed at 100 Hz, and outputs were additionally subsampled to 50 Hz by retaining every second sample for alignment with behavioral and neural data.

### Wireless Recording with WILD and synchronization with external devices

Electrophysiological signals and front view videos were recorded using the WILD system^30^. WILD devices were fitted with standard Omnetics neural connectors and connected to silicon probes.

For front-view imaging, a NanEye-C camera was connected to the WILD system through a flexible printed circuit (FPC) ribbon cable. The camera was housed in a 3D-printed enclosure shielded with copper foil and fitted with an infrared-cut filter to preserve color fidelity during outdoor recordings. Video was acquired at a resolution of 320 x 320 pixels, at 50 frames per second (fps) for video-only recordings or 16 fps during simultaneous electrophysiological recording. Video data was stored on the onboard SD card and downloaded after recording. Device-to-device synchronization was achieved using a host-device synchronization cable to ensure sample-to-sample alignment across loggers in a single animal. Camera triggers were acquired through a GPIO-USB interface and timestamped using the host PC clock, which was calibrated against network time before recording. Logger clocks were synchronized to the host using the WILD Bluetooth synchronization protocol. Bidirectional timestamp exchanges recorded transmission and reception times on the host and loggers to estimate clock offsets and communication delays. These exchanges were repeated before and during recording to track timing differences. Because the host and loggers used independent crystal oscillators, residual clock offsets and drift were corrected post hoc as part of the WILD console protocol. The corrected timestamps placed electrophysiological recordings and camera events on a common time base.

### Quantification and statistical analyses

#### Spike sorting and single-unit classification

Spike sorting was performed semiautomatically using KiloSort (https://github.com/cortex-lab/KiloSort/), followed by manual curation using the software Phy (https://github.com/kwikteam/phy/) and custom-designed plugins (https://github.com/petersenpeter/phy-plugins/) to obtain well-isolated single units. Cluster quality was assessed by manual inspection of waveforms and auto-correlograms, and by isolation distance metrics. Multi-units, noise clusters or poorly isolated units were discarded from further analysis. Well-isolated units were classified into putative cell types using the MATLAB package, Cell Explorer^55^ (https://github.com/petersenpeter/CellExplorer/). Spiking features such as auto-correlogram, spike waveform and putative monosynaptic connections derived from short-term cross-correlograms (CCGs), were used to characterize and classify well-isolated units^40^. Three cell types were assigned: putative pyramidal cells, narrow waveform interneurons and wide waveform interneurons (Supplementary Fig. S1g–l). The two key metrics used for this separation were burst index and trough-to-peak latency. Burst index was determined by calculating the average number of spikes in the 3–5-ms bins of the spike auto-correlogram divided by the average number of spikes in the 200–300-ms bins. To calculate the trough-to-peak latency, the average waveforms were taken from the recording site with the maximum amplitude for the averaged waveforms of a given unit. Only putative pyramidal cells were used for further analysis, unless otherwise specified.

#### Spike sorting quality

Unit quality was assessed separately for each recording epoch using SpikeInterface 0.104.8^56^ and curated Kilosort/Phy assignments. Recordings were band-pass filtered at 300–6,000 Hz and median-referenced within each shank. Analyses used 100-μm channel neighborhoods, up to 500 randomly sampled waveforms per unit (−1 to 2 ms), and five whitened principal components per channel. Quality measures were reported for active units manually classified as good; all clusters provided the background for isolation estimates. Signal-to-noise ratio was the largest absolute template amplitude divided by channel noise. Presence ratio was the fraction of 60-s bins containing at least one spike. The interspike-interval violation ratio^57^ was

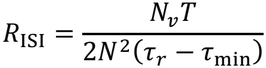

where N_v_ is the number of consecutive intervals shorter than τ_r_ = 1.5 ms, N is spike count, T is epoch duration, and τ_min_ = 0. Isolation distance ^58^ was the mth smallest squared Mahalanobis distance of background spikes from the unit’s principal-component distribution.

#### Waveform stability

Median waveform templates were computed from up to 600 randomly selected spikes in each full epoch and its two equal-duration halves. Waveform similarity was the Pearson correlation between concatenated channel-by-time samples over −0.8 to 0.8 ms, using the reference template’s channel set for both templates. The reference channel had the largest peak-to-peak amplitude in this interval. Spatial amplitude *a*_*c*_ was the maximum absolute template voltage over −1.25 to 1.25 ms. Spatial decay and its similarity were adapted from UnitMatch ^59^ and calculated as

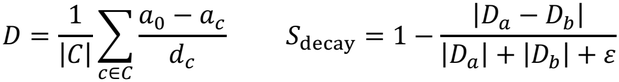

where a_o_ is reference-channel amplitude, *d*_*c*_ is distance from that channel, C is the selected neighboring-channel set, and ε is machine precision. Stability was measured between halves of an epoch and between indoor and outdoor templates of the same unit.

### Spatial firing maps and place cell classification

Spatial firing maps were calculated separately for indoor and outdoor epochs using putative hippocampal pyramidal neurons during running >5 cm/s. Position was divided into 5 × 5 cm bins, and firing rate was spike count divided by running occupancy. Bins occupied for <100 ms were set to zero before Gaussian smoothing (σ = 5 cm). Place cells required spatial information^60^ p <0.01 against circular-shift surrogates, peak rate ≥2 Hz, coherence^61^ z ≥0.6, and at least one field. Epochs required ≥ 50% spatial coverage.

Fields were detected by hierarchical thresholding^11^, starting at 1 Hz in 0.05-Hz steps. Connected regions required ≥15 bins (375 cm^2^), peak rate ≥3 Hz and an estimated ≥20 spikes; qualifying subfields were retained as thresholds increased. Mean field area was averaged across a neuron’s fields, and the largest-to-smallest area ratio required at least two fields. Spatial selectivity was peak rate divided by occupancy-weighted mean rate; sparsity followed Skaggs (1996)^62^.

The in-field/out-of-field firing rate ratio compared occupancy-weighted rates inside and outside the union of detected fields. Information rate was information per spike multiplied by mean firing rate. Field density was field count divided by the occupancy-derived boundary area. Place-cell fractions used the basic criteria above; active-cell fractions required mean rate >0.02 Hz and peak rate >2 Hz among neurons firing in all retained epochs.

Sensitivity analyses varied field-detection thresholds, place-cell criteria and map-building settings. Parameter effects were the outdoor-minus-indoor difference in recording-day mean field number and log_2_(outdoor/indoor) of mean field area. Percentile 95% confidence intervals used 10,000 animal-clustered bootstrap samples, retaining all days from each sampled animal. Detector sweeps kept baseline place-cell membership; map sweeps reassessed it, with both using cells qualifying in both environments. Classification sweeps selected cells independently within each environment. A further control reapplied the occupancy mask after smoothing and redetected fields with a 200 cm^2^ minimum area; place cells were reclassified and epoch means compared across paired days.

### Spatial stability and population vector similarity

Stability was the Pearson correlation between half-epoch maps across bins occupied for ≥100 ms in both halves, requiring ≥50 running spikes per half and ≥5 shared bins. Null correlations used up to 200 distinct circular shifts of the second-half running-position sequence.

Dependence on field number was assessed in eight approximately equal-count, tie-preserving groups within each environment and arena size. To assess whether field-count differences persisted after adjustment, Poisson models included recording-day effects, then total running spike count (log-transformed) and stability (Fisher-transformed). Outdoor/indoor count ratios used recording-day-clustered confidence intervals.

Population vectors contained the rates of all CA1 pyramidal neurons meeting the basic place-cell criteria in each bin occupied for >100 ms. Similarity was the Pearson correlation across neurons for each distinct bin pair. Correlations at separations d <50 cm were fitted by an exponential decay with an offset.

### Bayesian position decoding

Position decoding used stable putative CA1 pyramidal neurons from recordings screened for sustained running activity. Tuning maps used running >5 cm/s, 3 × 3 cm bins, and Gaussian smoothing with σ = 3 cm. Spike counts were accumulated in nonoverlapping 250-ms bins. The posterior probability was calculated using independent-Poisson Bayesian decoding^63^. Decoded position was the center of the bin with highest posterior probability. Error was Euclidean distance from tracked position interpolated to the time-bin center, summarized by its epoch median. Tuning and decoding used the same running data. Epochs with fewer than 40 CA1 pyramidal neurons were excluded.

### Trajectory occupancy and speed controls

Stereotypical trajectories were labeled manually and matched between environments for occupied area, straightness and lateral spread. Straightness was endpoint displacement divided by path length; lateral spread measured dispersion perpendicular to the trajectory’s principal axis.

Occupancy and dwell time were matched by mapping running positions onto a shared normalized grid based on the smaller physical extent along each axis. Bins required ≥0.2 s occupancy in both environments, and running samples were retained to equalize dwell time within each bin. Field measurements were recomputed on the matched data.

Speed matching was performed within recording days using 5-cm/s bins over 5–60 cm/s. Both environments retained the smaller available sample count in each bin. Five random seeds were checked for adequate running-time and spatial coverage; comparisons used the first seed.

All three controls retained the same neurons identified as strict place cells in either original full-data environment. Outcomes were averaged within epochs and compared across paired recording days.

### Visualization of neural manifolds

All the simultaneously recorded cells that pass the cell inclusion criteria and fired at least 200 spikes during running periods were included in manifold analyses. For each behavioral session, spike counts were taken in 500-ms bins and smoothed with a 1-s moving window. Only running periods were included, and bins with spikes from <5 cells were discarded. Two different unsupervised dimensionality reduction methods were used to visualize neural manifolds: latent manifold tuning (LMT; ^15,64^) and uniform manifold approximation and projection (UMAP;^16,65^).

**UMAP** (https://www.mathworks.com/matlabcentral/fileexchange/71902; v4.2.1) was used to visualize manifold shape. We run UMAP on the *n*-dimensional neural data (*n* for number of simultaneously recorded cells) without any labels (i.e., unsupervised) to extract low-dimensional neural manifolds. The hyperparameters for UMAP were as follows: ‘*<u>n_dim’</u>* = 3, ‘*metric’* = ‘cosine’, ‘*n_neighbours’* = 20 and ‘*min_dist’* = 0.6, similar to previous studies ^16,20^.

We also used LMT to visualize the Euclidean distance between latent neural states relative to the physical spatial locations (Fig. 2a,b;^15^). The LMT model assumes that neurons fire according to a Poisson process, and the observed Poisson spikes are governed by temporally smoothed latent variables and a set of nonlinear tuning curves, which are smoothly tuned to the latent variables. This model can simultaneously extract the latent dynamics and tuning curves on the *n*-dimensional neural data in an unsupervised manner. The nonlinear tuning curves thus provide the mapping between the low-dimensional latent structure (i.e., neural manifold) and high-dimensional spiking responses.

### Embedding and intrinsic dimensionality

We quantified the effective linear embedding dimensions of neural representation using participation ratio^66^. All the simultaneously recorded cells that pass the cell inclusion criteria and fired at least 200 spikes during running periods (running speed > 5 cm/s) were included. We performed principal component analysis (PCA) on the *n*-dimensional neural data (*n* for number of simultaneously recorded cells) and calculated the participation ratio of the covariance eigenvalue spectrum (Fig. 2f):

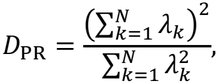

where *λ*_*k*_ is the variance explained by the *k*-th principal component. The participation ratio provides a continuous estimate of the number of dimensions contributing to representational variance: it approaches one when variance is concentrated along a single axis and equals *d* when variance is distributed equally across *d* nonzero components.

We estimated intrinsic dimensionality using the correlation dimension, which quantifies how the number of neighboring observations increases with neighborhood radius^67^. For each dataset, we retained the leading *k* principal components (*k* = the number of embedding dimensions, as described above), projected the input representations (i.e., the *n*-dimensional neural data) onto the *k* principal components, and randomly selected 300 observations without replacement. For each base point *i*, we counted the other observations within Euclidean distance *r*, as follow:

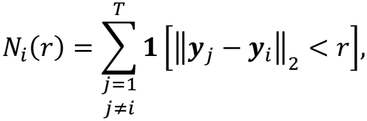

where *y*_*i*_ is the PCA-projected representation and **1(.)** is the indicator function. Neighbor counts were averaged across the *B* (*B* = 300) base points:

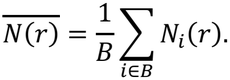

The minimum radius, *r*_*min*_, was selected such that 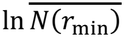 was approximately one, and the maximum radius was set to 10*r*_*min*_. We evaluated 30 log spaced radii within this interval. Following the implementation discussed above, linear regressions were fitted to consecutive windows of 10 radii in the relationship between 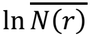 and ln *r*. The slope of the window with the highest coefficient of determination (*R*^*2*^) was taken as the correlation-dimension estimate:

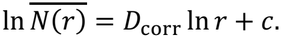

Thus, *D*_*corr*_ describes the scaling of neighborhood size over the selected range of distances, providing a finite-scale estimate of intrinsic dimensionality.

To assess sensitivity of embedding and intrinsic dimensions to sample selection, we performed bootstrap estimation (*n* = 100 iterations). In each iteration, 300 time bins were randomly selected without replacement from the neural representation matrix, and the embedding and intrinsic dimensions were estimated for that subsample.

### Trajectory predictability

To characterize the structure of behavioral trajectories, we constructed a state transition matrix whose elements were the transition probability from one location to another (Fig. 2h,i). Positions visited by the animal during running periods were assigned to the nearest locations on a 20 x 20 grid, with each grid location treated as a discrete state. We then estimated transition probabilities *T*_*ij*_ from transitions between consecutive position samples. Self-transitions (*T*_*ii*_) were excluded, and the remaining outgoing probabilities were renormalized (∑_*j≠i*_ *T*_*ij*_ = 1). Predictability was defined as the maximum outgoing transition probability (*P*_*i*_ = max(*T*_*ij*_)). We then calculated the relative increase over the theoretical random-walk reference (*P*_*RW*_;^68^), where positive values indicate greater next-state predictability than the random-walk reference, whereas zero indicates equivalent predictability.

### Trajectory dimensions

To quantify behavioral trajectory dimensionality^69^, we constructed a spatially resolved representation of movement heading. Heading direction during running periods was estimated from successive displacements in position data. For each bin, we calculated the mean *x* and *y* coordinates and the circular mean heading direction and constructed a behavioral-trajectory matrix *B*(*t*) (*t* is the time bin) by discretizing spatial range was into a 15 x 15 grid. The effective linear dimensionality using the participation ratio (see *Embedding and intrinsic dimensions*) of *B* was measured as trajectory dimensions.

### Behavioral feature dimensionality

We summarized pose tracking and IMU measurements into 21 features describing locomotion, body configuration, head orientation and acceleration in 500-ms bins during continuous movement (≥5 cm/s). Angular variables used sine/cosine representations. Features were standardized using a shared, equally weighted indoor/outdoor reference, and bin counts were matched within recording days by subsampling without replacement. Embedding and intrinsic dimensions were estimated using covariance participation ratio and correlation dimension after PCA, respectively, as described above.

### Manifold thickness

Population vectors from the running bins of each epoch were zscored. The two position-aligned axes were the first two left singular vectors of the cross-covariance ^70^ between this activity and the z-scored *x* and *y* positions, as in partial least squares correlation. With *λ*_pos,1_ and *λ*_pos,2_ the variances along these axes and *λ*_res,1_ the largest variance in the subspace orthogonal to them, thickness^71^ was

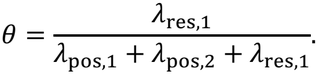

### Persistent entropy (Fig. 2e)

Following Gardner et al.^19^, for each epoch we kept the 80% of running bins with the highest mean activity across neurons, z-scored each neuron across these bins and projected the data onto their first five principal components. A fuzzy neighbourhood graph was built from cosine distances as in UMAP (1,500 nearest neighbours); memberships were symmetrized by fuzzy union and converted to distances by taking their negative logarithm (infinite for pairs without an edge). The graph was reduced to 1,200 points by greedy density downsampling, repeatedly keeping the point with the largest summed membership to the points not yet kept, and rebuilt on these points (800 nearest neighbours). Vietoris–Rips persistent homology up to dimension 2 was computed with Ripser (coefficients in Z/2, no distance threshold). For homology dimension *q* (1 or 2), with *l*_*i*_ the lifetimes of the *m*_*q*_ finite bars, the normalized persistent entropy^72^ is

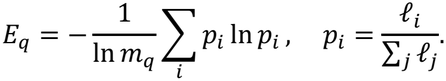

The manifold entropy shown in Fig. 2e is the mean of *E*_1_ and *E*_2_, weighted by each dimension’s total bar lifetime.

### Firing rate tuning to speed and head orientation

Speed tuning used 100-ms spike-count bins, and 2-cm/s speed bins over 0–200 cm/s. Curves were Gaussian-smoothed with σ = 2 bins (4 cm/s). Speed score was calculated as the Pearson correlation between the temporally smoothed firing rate (σ = 250 ms) and speed over 2–60 cm/s^73^.

Pitch and roll were linearly interpolated to neural time bins; signed head–body angle used circular interpolation. Angular tuning used movement ≥5 cm/s, 5° bins with ≥0.4 s occupancy, and Gaussian smoothing (σ = 10°). Ranges were ±90° for pitch, ±120° for roll and ±75° for head–body angle. Modulation depth was

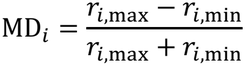

where r_i_,_max_ and r_i_,_min_ are the maximum and minimum supported smoothed rates. Mean head modulation depth averaged pitch, roll and head–body values within each neuron, then across neurons within each epoch.

Information about position, speed, pitch, roll, and head–body angle was quantified using the occupancy-weighted information-per-spike measure^60^.

### Poisson GLM

To quantify the dependence of neuronal spiking on position, speed and head orientation, we used a Poisson generalized linear modeling framework similar to that described by Hardcastle et al. (2017)^37^. Models were fitted separately for each neuron and recording session. The expected spike count was modeled as an exponential function of the weighted contributions of the included covariates:

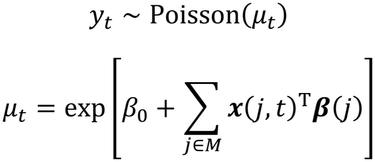

where y_t_ is the observed spike count, μ_t_ is the expected count per 20-ms bin, β_0_ is the intercept, and M denotes the included covariates. The summation runs over all covariates j in M. Each covariate was represented by a one-hot vector **x**(j, t), with one reference category omitted, and its coefficient vector was denoted by **β**(j). The superscript T denotes transposition. The five candidate covariates were position, speed, roll, yaw and pitch. Models included main effects only. Predicted firing rates were obtained by dividing μ_t_ by the bin duration, Δt = 0.02 s.

Model parameters were estimated by maximizing the penalized Poisson log-likelihood using L-BFGS-B optimization.

Performance was evaluated using ten-fold cross-validation. Predictive performance was quantified as the held-out log-likelihood improvement over a constant-rate model, expressed in bits per spike:

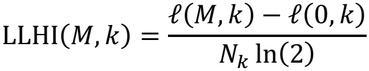

where *l*(M, k) and *l*(0, k) are the model and constant-rate log-likelihoods on test fold k, respectively, and N_k_ is the number of observed spikes in that fold. Overall performance was calculated as the unweighted mean of fold-level LLHI values, excluding folds containing no spikes.

Covariates were selected independently for each neuron using greedy forward selection. The contribution of each selected covariate was quantified using a drop-one analysis. Each covariate was removed from the final model, and the remaining covariates were refitted using the same cross-validation partitions. Population summaries included finite contributions from putative pyramidal cells with a mean firing rate of at least 0.01 Hz over the original recording.

### Mixed-selectivity score

Mixed selectivity was quantified using a score based on the participation ratio (PR) of GLM coefficient energies across behavioral covariates, reflecting the extent to which a neuron’s modulation was distributed across multiple variables.

For each neuron *i*, the GLM selected by forward search was refitted using all retained frames from the corresponding session. For each behavioral covariate *v*, the coefficient energy was calculated as the sum of squared coefficients associated with its one-hot-encoded categories:

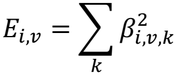

where β_i_,_v_,_k_ denotes the fitted coefficient for category *k* of covariate *v*. The intercept and reference category were excluded from the calculation. Covariates absent from the selected model were assigned zero energy. The number of behavioral covariates was fixed at V = 5, corresponding to position, speed, roll, pitch, and head–body angle.

The distribution of coefficient energies across covariates was quantified using the participation ratio:

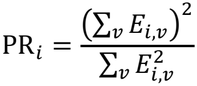

The participation ratio ranges from 1 when all coefficient energy is concentrated in a single covariate to 5 when energy is equally distributed across all five covariates. Higher values therefore indicate a more distributed representation across behavioral variables.

The mixed-selectivity score was defined as a rescaled participation ratio:

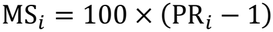

Thus, the MS score ranges from 0 for neurons with coefficient energy concentrated in a single covariate to 400 for neurons with equal coefficient energies across all five covariates. Only neurons with at least one covariate selected by forward search were included in the analysis. MS scores were calculated for individual neurons and subsequently averaged within each session.

### Theta state and cycle detection

Brain states were scored based on LFP spectral features and estimated EMG^74^. EMG was estimated from high-frequency interchannel correlations^52^. Active theta periods required theta and EMG metrics above session-specific thresholds. Cycles were delimited by successive peaks using waveform-based detection^75^, with a 4–12-Hz reference and peak/trough refinement on the 1–80-Hz LFP. Cycles lasting 100–200 ms and passing amplitude screening were retained. Cycle-based assembly analyses used cycles entirely within task theta periods with mean running speed >5 cm/s.

### Cell assembly detection and activation analyses

Assemblies were detected separately for indoor and outdoor task epochs during theta states using CA1 pyramidal neurons with >100 spikes and at least five eligible neurons. Assembly detection followed the PCA/ICA framework of Lopes-dos-Santos and colleagues^76^. Spike counts in nonoverlapping 20-ms bins were standardized within neurons. Principal components were retained when their eigenvalues exceeded the Marchenko–Pastur bound. FastICA^77^ with unit-variance whitening extracted that number of components. Weight vectors were normalized to unit length and oriented with the largest-magnitude weight positive. Membership was assigned by Otsu thresholding^78^ of absolute weights, minimizing weighted within-class variance; only components with at least one member and all member weights of the same sign were retained. Activation was calculated from 10-ms spike counts smoothed with σ = 20/√10 ms (6.32 ms), standardized within neurons across the full recording.

Binary words were vectors of assembly activation indicators for each cycle. Their diversity was Shannon entropy^79^ over word frequencies, including the all-zero word:

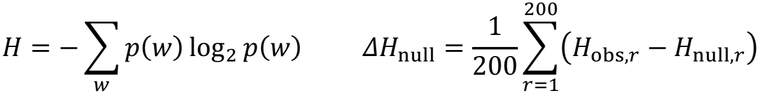

where p(w) is the fraction of cycles with word w.

Within-cycle evenness was normalized Shannon entropy of each assembly’s share of peak activation above 5, normalized by the logarithm of the number of active assemblies. Cycles required at least two active assemblies; epochs were summarized by median evenness. Positive mean load was the mean of each assembly’s cycle-mean activation clipped at zero; its inequality across assemblies was quantified by the Gini coefficient.

Member tuning similarity was the median pairwise Pearson correlation of members’ firing maps, summarized by the median across assemblies within each epoch. Pattern similarity was the mean signed cosine similarity between weight vectors. Events per cycle counted assembly activations with peak ≥5; mean raw activation was averaged across assemblies and cycles without clipping negative values.

Pattern stability was assessed by splitting each task’s theta intervals at half their cumulative duration and detecting assemblies independently in each half. Each first-half pattern was matched to the second-half pattern with maximum absolute cosine similarity, allowing many-to-one matches. A 200-repetition null independently permuted neuron identities within second-half patterns. Mean best-match similarity was expressed as a z-score relative to the distribution of shuffled epoch means.

Expression stability used full-epoch assemblies and divided retained cycles at half their cumulative duration. For each half, we measured positive mean load, the fraction of cycles with peak ≥5, and mean peak activation conditional on meeting that threshold. Indoor/outdoor comparisons used paired recording-day summaries and two-sided Wilcoxon tests; observed-versus-null pattern stability used one-sided tests.

### Visual scene similarity and dimensionality

Head-mounted camera video frames recorded during continuous movement (>5 cm/s for ≥1 s) were converted to grayscale, resized to 64 × 64 pixels and standardized within each frame to remove mean brightness and contrast differences. Invalid images and tracking gaps were excluded. Visual similarity was the pixel-wise Pearson correlation between frames sampled within sessions at straight-line position separations of 5–100 cm. Mean correlations were expressed relative to the 5-cm baseline, with 95% animal-bootstrap confidence intervals (5,000 resamples). Decay slopes were compared within each animal using 5,000 movement-bout bootstrap resamples and Holm correction across animals. The significance annotation required concordant, significant effects in all four animals.

Visual effective dimension was the participation ratio of image covariance eigenvalues after centering each pixel across frames. Each session contributed 165 contrast-normalized images sampled from a 2-Hz candidate grid, repeated 20 times.

### Model architecture and behavioral trajectories

We constructed a two-stage feedforward firing-rate model to investigate how spatial input structure and behavioral modulation influence place-field properties and population dimensionality. The model followed the general principle that spatially structured inputs can be transformed through linear mixing and threshold-linear activation to generate spatially selective neuronal responses^80–82^.

A virtual animal explored a unit-square arena for 3,600 s at a temporal resolution of 20 ms. Running speed followed a bounded Ornstein–Uhlenbeck process with a mean of 0.18 arena widths/s, a time constant of 1.4 s, and a noise amplitude of 0.075. Movement direction evolved as a random walk, and position was updated according to the instantaneous speed and heading, with reflecting boundary conditions at the arena edges. Head pose variables (yaw, pitch, and roll) were generated using mean-reverting stochastic processes. Yaw was constrained to ±60°, while pitch and roll followed independent processes with time constants of 0.38 and 0.48 s, respectively. Identical behavioral trajectories were used across indoor and outdoor conditions and both model stages, ensuring that differences in neuronal activity arose from the input representations rather than behavioral variability.

### Spatial and behavioral inputs

For each environment, we generated independent spatial maps on a 32 × 32 grid by smoothing Gaussian white noise with a two-dimensional Gaussian kernel. Each map was standardized to zero mean and unit variance and sampled along the simulated trajectory using bilinear interpolation. The resulting spatial time series were standardized and randomly projected onto 32 sensory channels:

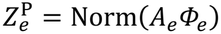

where Φ_e_ represents the spatial input time series, A_e_ is a Gaussian random mixing matrix with row-wise unit-norm weights, and e denotes the environment. Indoor and outdoor conditions differed in both the number of independent spatial maps (R = 12 and 24, respectively) and their Gaussian smoothing widths (L = 4 and 2 spatial bins, respectively). Thus, outdoor spatial inputs exhibited shorter spatial correlation lengths and higher input dimensionality.

Behavioral inputs were constructed from speed and three head pose variables (yaw, pitch, and roll). Speed, pitch, and roll were each represented by six cubic B-spline basis functions, while yaw was represented using sine and cosine harmonics of orders one and two, yielding 22 behavioral features in total. These basis functions were individually standardized across time and randomly projected onto the same 32 sensory channels:

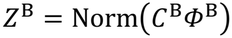

where Φ^B^ denotes the behavioral basis functions and C^B^ is a Gaussian random coefficient matrix with row-wise unit-norm weights. The behavioral representation and its mixing weights were shared across indoor and outdoor conditions.

The normalization operator Norm subtracted the temporal mean of each sensory channel and applied a common scaling factor such that the mean variance across channels equaled one. Unlike individual channel-wise standardization, this procedure preserved relative differences in channel variance.

### Two-stage input integration and neuronal output

The model consisted of two stages incorporating spatial inputs alone (S1) or both spatial and behavioral inputs (S2):

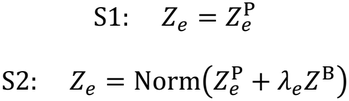

where λ_e_ controls the relative strength of behavioral inputs. The behavioral gain was set to λ = 0.25 indoors and λ = 0.50 outdoors. Since the spatial and behavioral components were separately normalized before combination, the gain controlled their relative contributions to sensory-channel variance. The subsequent normalization maintained equal overall input variance across stages and environments, allowing changes in input composition to be examined independently of total input variance.

Sensory activity was projected onto 300 output neurons through a shared random weight matrix W. Each row of W was sampled from a Gaussian distribution and normalized to unit Euclidean norm. Neuronal firing rates were generated using a threshold-linear activation function:

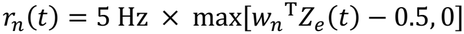

where w_n_ denotes the output-weight vector of neuron n. Output weights were shared across indoor and outdoor conditions and both model stages within each realization. The model generated deterministic firing rates without Poisson spike sampling.

### Model realizations and parameter ablations

To account for variability across simulated subjects, the spatial smoothing width (L), spatial input rank (R), and behavioral gain (λ) were independently sampled around their environment-specific mean values. L and λ followed mean-preserving log-normal distributions with a coefficient of variation of 10%, while R was sampled from a rounded normal distribution with a standard deviation of 4. Indoor and outdoor parameters were sampled independently.

We performed three one-factor ablations to evaluate the contributions of spatial correlation length, spatial input dimensionality, and behavioral input strength. For each ablation, the corresponding outdoor parameter (L, R, or λ) was matched to its paired indoor value, while all other parameters remained unchanged. Each ablation used the same random seed and shared the behavioral trajectory, output weights, and unaffected random components with the corresponding full-model realization. This design isolated the contribution of each parameter while minimizing variability arising from random initialization.

Each condition was evaluated across 20 independent model realizations.

### Place-field analysis

Spatial firing-rate maps were constructed by accumulating expected firing rates and occupancy on a 32 × 32 spatial grid. Both accumulated firing rates and occupancy were smoothed with a Gaussian kernel (width = 0.85 spatial bins), and occupancy-normalized firing rates were subsequently calculated.

Neurons with peak spatial firing rates below 1 Hz were excluded from place-field identification. Candidate place fields were defined as spatial regions with firing rates exceeding 33% of the neuron’s peak rate. Spatially connected regions were identified using eight-neighbor connectivity, and only regions containing at least 10 spatial bins were retained as place fields. A model place cell was defined as a neuron containing at least one accepted place field.

The mean number of place fields per place cell was calculated across neurons with at least one accepted field. Mean field area was calculated across all accepted fields, assigning equal weight to each field, and expressed as a percentage of the total arena area.

### Population dimensionality

Population dimensionality was quantified using the participation ratio (PR) and intrinsic dimension (ID), following the same procedures described in the *Embedding and intrinsic dimensionality* section. Both measures were computed from the simulated population activity.

### Statistical analysis

Data analysis was performed using custom routines in Python, MATLAB (MathWorks). No specific analysis was used to estimate minimal population sample or group size, but the number of animals, sessions and recorded cells was larger or similar to those employed in previous related work^11,15,40,48^. Unless otherwise noted, unpaired and paired comparisons used Mann–Whitney U and Wilcoxon signed-rank tests, respectively; session-level pairing was by recording day. ANOVA and Friedman tests assessed multiple-group differences; arena-size analyses included environment, size and their interaction. Paired-cell field-count changes used a sign test. Pooled information contrasts used DABEST ^83^ to estimate unpaired mean differences with 95% bias-corrected and accelerated bootstrap confidence intervals (5,000 resamples) and P values from 5,000 label permutations. Boundary-distance-bin comparisons used Benjamini– Hochberg correction. Unless otherwise specified, tests were two-sided with *p* <0.05 (\**p*<0.05, \*\**p*<0.01, \*\*\**p*<0.001, \*\*\*\**p*<0.0001). Error bars show SEMs or 95% confidence intervals, as indicated. Boxplots show medians, 25th–75th percentiles and whiskers extending to the most extreme values within 1.5 interquartile ranges, unless indicated otherwise.

## Code availability

Custom scripts used in this study can be downloaded from Github: https://github.com/ayalab1/neuro_py and https://github.com/ayalab1/neurocode.

## Acknowledgments

The authors thank Ruben Portugues, Ian Ellwood, Yuma Osako, Jesse Goldberg, Dan Levestein and members of the Oliva and Fernandez-Ruiz labs for providing useful feedback on the manuscript. This work was supported by NIH grant R01MH130367 and Whitehall Foundation (AO), NIH grant R01MH136355, DP2MH136496, Sloan Fellowship, Whitehall Research Grant, Klingenstein-Simons Fellowship, Pershing Square Foundation’s MIND Prize and Pew Biomedical Scholars Award (AFR), Klarman Fellowship and NIH grant K99MH142690 (WT).

## Author contributions

C.L., Z.Z., M.A., E.C-L. and A. F-R. performed the experiments. C.L., J.S., W.T., Z.Z. and H.C. analyzed the data. J.S. and A.F-R. designed and implemented the computational model. A.F-R. wrote the manuscript with inputs from all authors. A.F.R. and A.O. supervised the work.

