## Supplemental figures for "The hippocampal cognitive map of a natural environment"

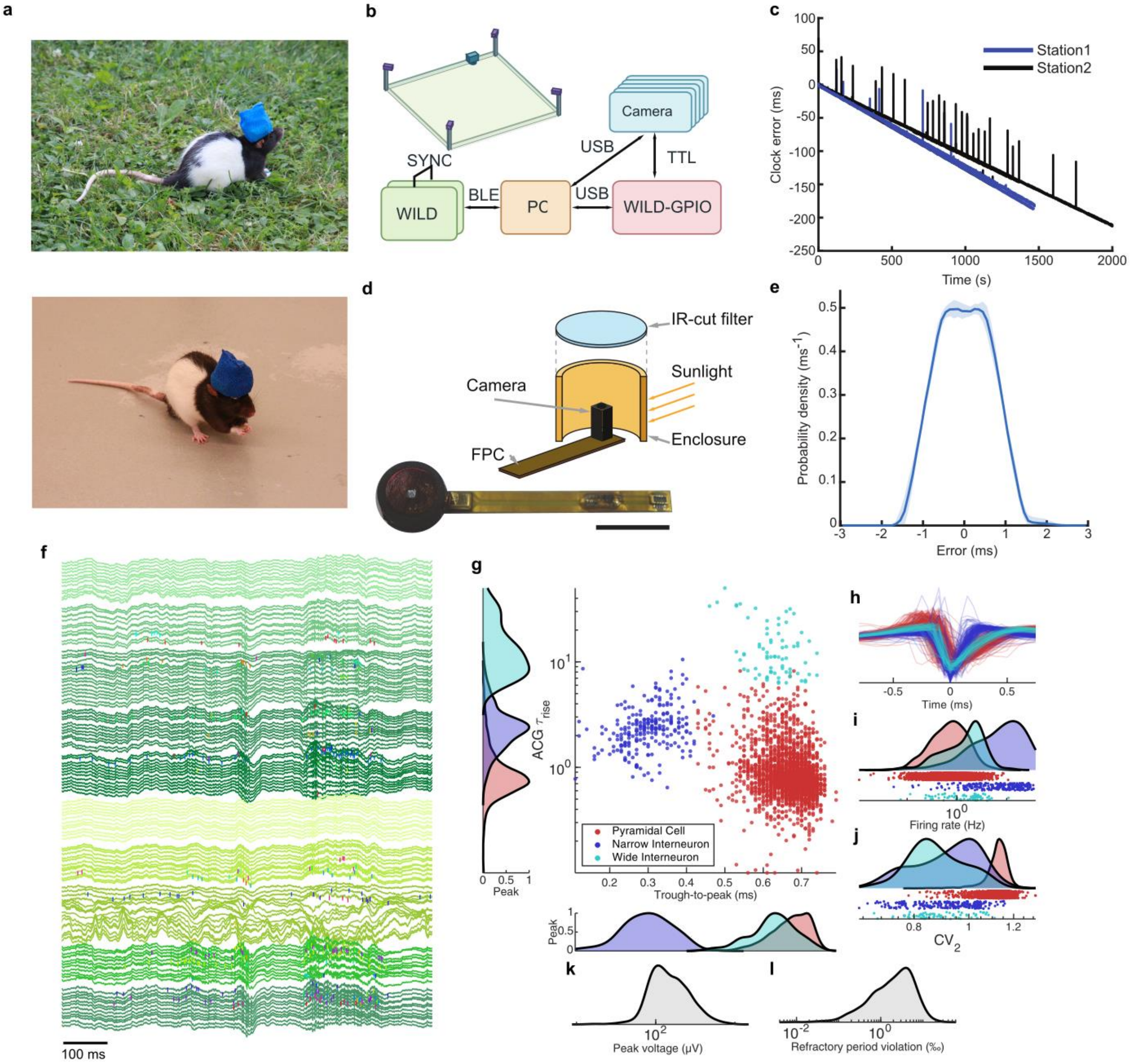



**Supplementary Fig. S1: Experimental setup, clock correction, and unit classification.** **a**) Photographs of a rat during foraging indoors (top) and outdoors (bottom). **b**) Schematic of the multi-camera recording setup, with the camera configuration shown in the inset. **c**) Head-mounted mini-camera assembly. The enclosure shields the camera from stray sunlight, and the infrared (IR)-cut filter reduces infrared light reaching the sensor. Inset: Photograph of assembled camera. Scale bar, 1 cm. **d**) Raw clock difference between the field-station computers and the WILD device versus recording elapsed time. Blue denotes PC1 and black denotes PC2. Dashed lines show the fitted offset and drift for each session. **e**) Distribution of residual clock differences after subtracting the fitted offset and drift. The solid line shows the mean histogram density ($n = 10$ sessions), and shading shows ±1 standard deviation across sessions. Median per-session RMS clock error was 0.66 ms after correction. **f**) Example bilateral hippocampal LFPs with 2 simultaneously recording loggers. **g-l)** Cell-type classification of 2797 total recorded CA1 neurons by spike trough-to-peak duration and autocorrelogram rise time (**g**), with spike waveforms (**h**), firing rates (**i**), and $CV_2$ (**j**). Red, pyramidal cells; blue, narrow interneurons; cyan, wide interneurons. **k-l**, Distributions of peak spike voltage (**k**) and refractory-period violations (**l**).

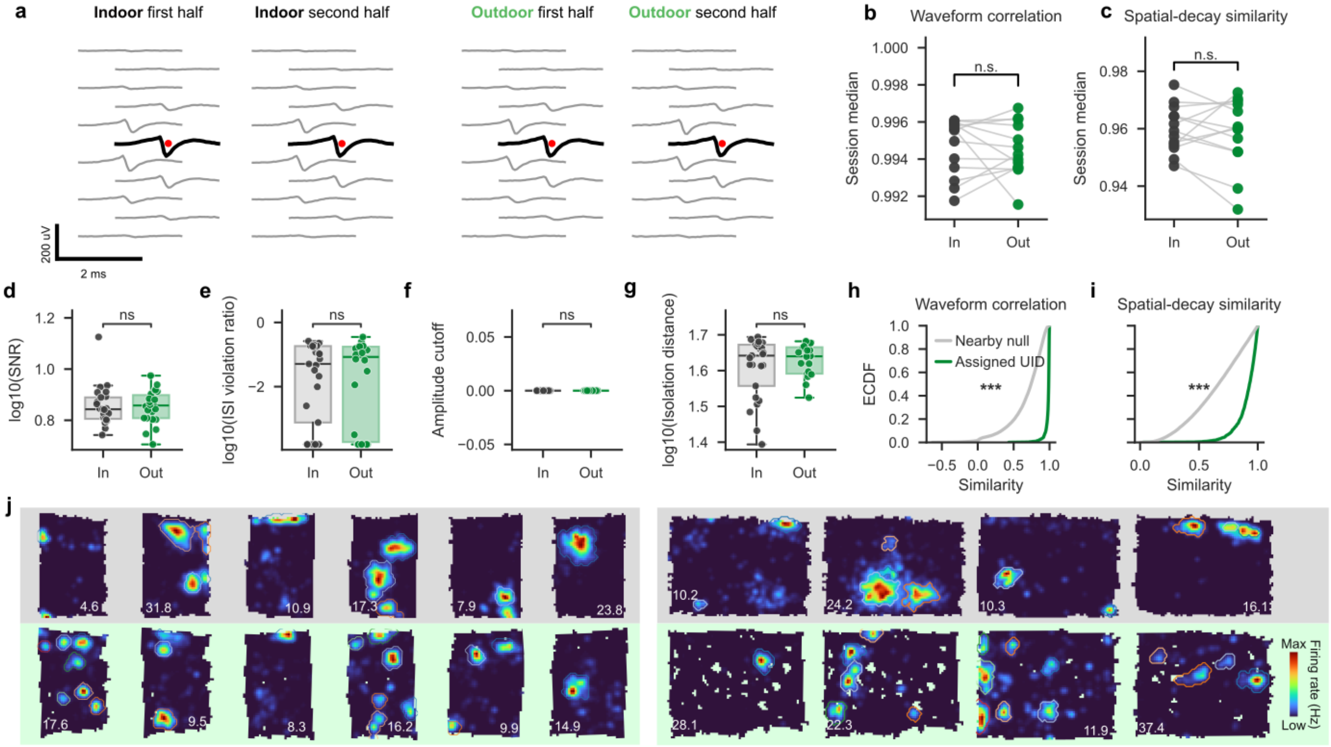


**Supplementary Fig. S2: Stability of unit recordings across indoor and outdoor environments. a**) Spike waveforms of an example unit in the first and second halves of indoor and outdoor sessions. Black traces and red dots mark the channel with the largest waveform amplitude in each half. Scale bars, 2 ms and 200 µV. **b,c**) Within-session waveform correlation (**b**) and spatial-decay similarity (**c**) between the two halves. Lines connect indoor and outdoor medians from the same session (13 sessions from 5 rats; two-sided Wilcoxon signed-rank tests, $P = 1$ and 0.5417, respectively). **d–g**) Unit quality metrics for 25 indoor and 22 outdoor epochs from 7 rats. Each dot is the median across units in one session. Shown are $\log_{10}$ signal-to-noise ratio (**d**), $\log_{10}$ interspike interval violation ratio (**e**), amplitude cutoff (**f**) and $\log_{10}$ isolation distance (**g**) (two-sided Mann–Whitney $U$ tests, $P = 0.66$, 0.99, 1 and 0.91, respectively). **h,i**) Empirical cumulative distributions of indoor–outdoor waveform correlation (**h**) and spatial-decay similarity (**i**) for 1,634 assigned pairs and 24,754 nearby control pairs from 5 rats. One-sided Wilcoxon signed-rank tests compared 1,613 assigned pairs with their respective median nearby controls ($P = 2.28 \times 10^{-264}$ and $1.13 \times 10^{-249}$, respectively). **j**) Indoor (top) and outdoor (bottom) firing-rate maps for 10 example CA1 units from 3 rats, shown for small (left) and medium (right) arenas. Columns pair maps from the same unit. Contours outline detected fields, and numbers indicate each map’s peak firing rate (Hz).

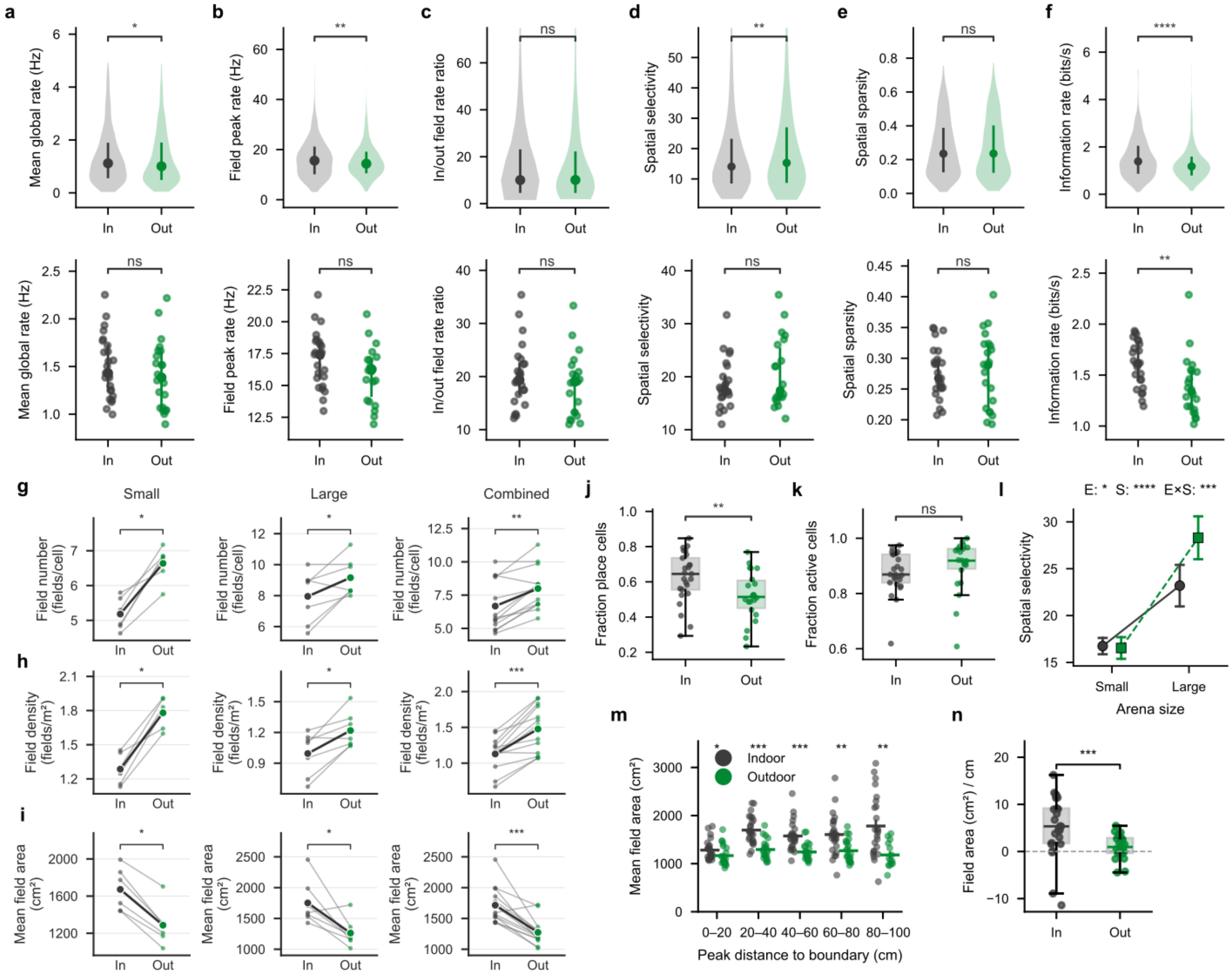


**Supplementary Fig. S3: Additional characterization of place-cell activity indoors and outdoors. a–f**) Mean global firing rate (**a**), field peak rate (**b**), in-field/out-of-field firing-rate ratio (**c**), spatial selectivity (**d**), spatial sparsity (**e**) and information rate (**f**). Upper plots show pool cells (n = 1,336 indoor and 999 outdoor). Lower plots show session means (n = 25 indoor and 22 outdoor). Dots and bars indicate medians and interquartile ranges. Two-sided Mann–Whitney $U$ test $P$ values for the upper/lower plots were 0.044/0.35 (**a**), 0.0057/0.079 (**b**), 0.85/0.32 (**c**), 0.0067/0.63 (**d**), 0.98/0.84 (**e**) and $1.18 \times 10^{-13}$/0.0021 (**f**). **g–i**) Mean field number per cell (**g**), field density (**h**) and mean field area (**i**) for small, large and combined arenas (6, 7 and 13 indoor–outdoor recording pairs, respectively, from 5 rats overall). Thin lines connect paired recordings, and bold lines connect group means. Indoor/outdoor means and exact two-sided Wilcoxon signed-rank $P$ values were 5.18/6.64, 7.95/9.16 and 6.67/7.99 fields per cell (**g**, $P$ = 0.031, 0.047 and 0.0012), 1.29/1.78, 0.99/1.22 and 1.13/1.48 fields per $m^2$ (**h**, $P$ = 0.031, 0.031 and $4.88 \times 10^{-4}$), and 1,67/1,28, 1,75/1,26 and 1,72/1,27 $cm^2$ (**i**, $P$ = 0.031, 0.031 and $4.88 \times 10^{-4}$). **j,k**, Fractions of place cells (**j**) and active cells (**k**) across 25 indoor and 22 outdoor sessions (two-sided Mann–Whitney $U$ tests, $P$ = 0.009 and 0.065, respectively). **l**, Spatial selectivity across arena sizes (mean ± 95% confidence intervals). N = 835 / 569 place cells for indoor/ outdoor small enclosures and n= 501 / 430 for large enclosures. Type II two-way ANOVA yielded $P$ = 0.0129 for environment (E), $8.08 \times 10^{-28}$ for arena size (S) and $8.94 \times 10^{-4}$ for E × S. **m**) Mean field area versus the distance from the field peak to the arena boundary. Bars show mean ± s.e.m. across sessions. Two-sided Mann–Whitney $U$ tests with Benjamini–Hochberg correction across bins yielded adjusted $P$ = 0.021, $3.25 \times 10^{-5}$, $1.11 \times 10^{-4}$, 0.0013 and 0.0013, in order of increasing distance. **n**, Per-session slopes from linear fits of field area versus peak distance over all available distances (n = 25 indoor and 22 outdoor sessions, two-sided Mann–Whitney $U$ test, $P$ = $5.75 \times 10^{-4}$).

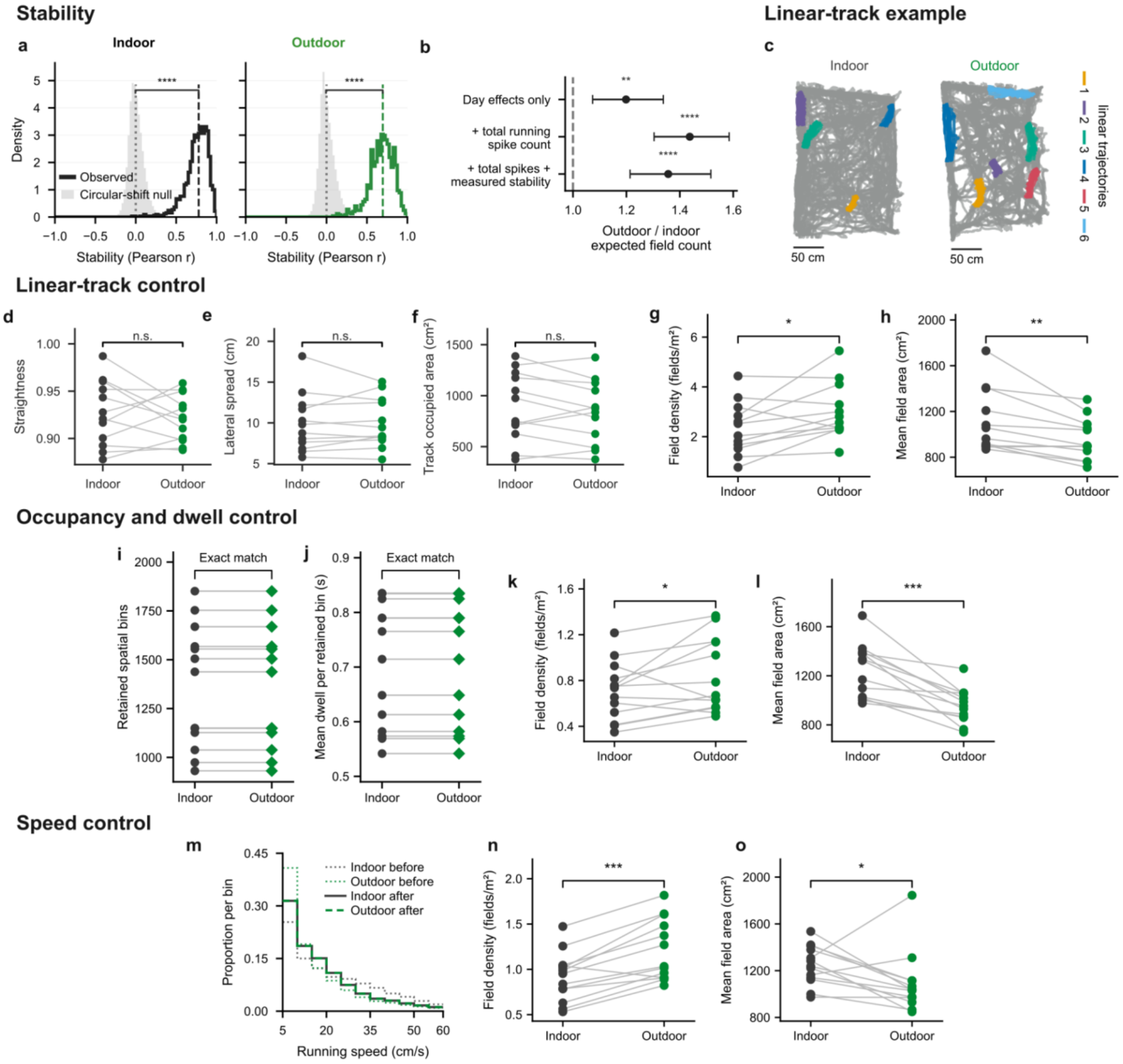


**Supplementary Fig. S4: Place-field stability and behavioral controls. a**) Observed split-half place-map stability (Pearson $r$) and circular-shift null distributions (n = 1,317 and 989 place cells from 22 indoor and 20 outdoor sessions, respectively. $P = 2.38 \times 10^{-7}$ indoors and $9.54 \times 10^{-7}$ outdoors, one-sided Wilcoxon signed-rank test). **b**) Outdoor-to-indoor expected field-count ratios (mean ± 95% confidence intervals) from Poisson models with recording-day fixed effects alone, with log(1 + total running spike count) added, and with Fisher-transformed split-half stability also added (n = 1,366 place cells from 13 paired recording days in 5 rats, two-sided coefficient tests with recording-day clustering, $P = 0.0038$, $3.32 \times 10^{-6}$ and $6.45 \times 10^{-5}$, respectively). **c**) Matched linear trajectories from one example session pair. Grey shows the full task trajectory, and identified linear trajectory clusters are colored. Scale bars, 50 cm. **d–h**, (**d**), lateral spread (**e**), occupied area per track (**f**), field density (**g**) and mean field area (**h**) on selected trajectory clusters (12 paired days from 4 rats, two-sided Wilcoxon signed-rank tests, $P = 0.52$, 0.91, 0.15, 0.027 and 0.0015, respectively). **i–l**, Retained spatial-bin count (**i**) and mean dwell time per retained bin (**j**) matched exactly between environments on all 13 paired days from 5 rats. Field density (**k**) and mean field area (**l**) were compared after matching (two-sided Wilcoxon signed-rank tests, $P = 0.0327$ and $2.44 \times 10^{-4}$, respectively). **m**) Running-speed distributions before and after within-day matching for an example session. **n,o**, Field density (**n**) and mean field area (**o**) after speed matching at the primary seed (13 paired days from 5 rats, two-sided Wilcoxon signed-rank tests, $P = 7.32 \times 10^{-4}$ and 0.048, respectively). Lines in **d–l** and **n,o** connect indoor and outdoor values from the same recording day.

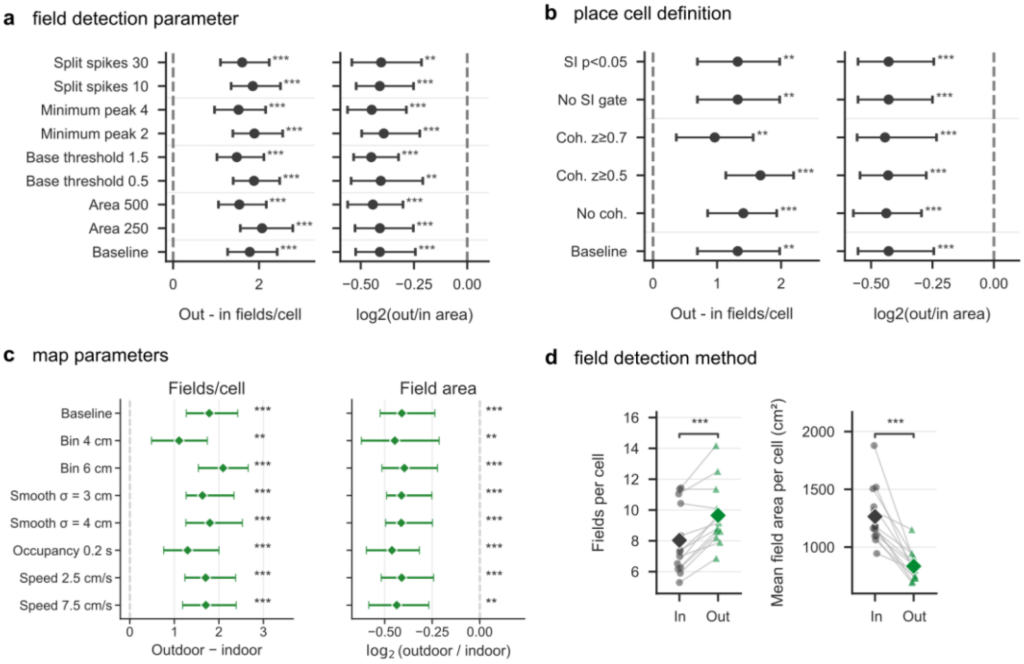


**Supplementary Fig. S5: Sensitivity of place-field results to analysis parameters.** All analyses used the same 13 paired indoor–outdoor recording days from 5 rats. In **a–c**) show mean ± 95% confidence intervals from bootstrapping by rat. All tests were two-sided Wilcoxon signed-rank tests, with permutation-based $P$ values in **c**. **a**) From top to bottom: minimum spike counts for field of 30 and 10, minimum peak rates of 4 and 2 Hz, base thresholds of 1.5 and 0.5 Hz, minimum field areas of 500 and 250 $cm^2$, and baseline. In that order, field-number $P$ values were $4.88 \times 10^{-4}$, $2.44 \times 10^{-4}$, $4.88 \times 10^{-4}$, $2.44 \times 10^{-4}$, $4.88 \times 10^{-4}$, $2.44 \times 10^{-4}$, $2.44 \times 10^{-4}$, $2.44 \times 10^{-4}$ and $2.44 \times 10^{-4}$. Field-area $P$ values were $1.71 \times 10^{-3}$, $7.32 \times 10^{-4}$, $4.88 \times 10^{-4}$, $7.32 \times 10^{-4}$, $4.88 \times 10^{-4}$, $1.22 \times 10^{-3}$, $4.88 \times 10^{-4}$, $2.44 \times 10^{-4}$ and $7.32 \times 10^{-4}$. **b**) From top to bottom: spatial-information $P < 0.05$, no spatial-information criterion, coherence $z \geq 0.7$, coherence $z \geq 0.5$, no coherence criterion and baseline. In that order, field-number $P$ values were $1.22 \times 10^{-3}$, $1.22 \times 10^{-3}$, $6.10 \times 10^{-3}$, $2.44 \times 10^{-4}$, $2.44 \times 10^{-4}$ and $1.22 \times 10^{-3}$. Field-area $P$ values were $4.88 \times 10^{-4}$, $4.88 \times 10^{-4}$, $4.88 \times 10^{-4}$, $4.88 \times 10^{-4}$, $2.44 \times 10^{-4}$ and $4.88 \times 10^{-4}$. **c**) From top to bottom: baseline (5-cm bins, Gaussian smoothing with $\sigma = 5$ cm), 4-cm bins ($\sigma = 6.25$ cm), 6-cm bins ($\sigma \approx 4.17$ cm), Gaussian smoothing with $\sigma = 3$ cm and $\sigma = 4$ cm, a minimum occupancy of 0.2 s, and speed thresholds of 2.5 and 7.5 cm $s^{-1}$. In that order, field-number $P$ values were $2.44 \times 10^{-4}$, $3.42 \times 10^{-3}$, $2.44 \times 10^{-4}$, $2.44 \times 10^{-4}$, $2.44 \times 10^{-4}$, $4.88 \times 10^{-4}$, $2.44 \times 10^{-4}$ and $2.44 \times 10^{-4}$. Field-area $P$ values were $4.88 \times 10^{-4}$, $1.22 \times 10^{-3}$, $4.88 \times 10^{-4}$, $2.44 \times 10^{-4}$, $4.88 \times 10^{-4}$, $2.44 \times 10^{-4}$, $4.88 \times 10^{-4}$ and $1.22 \times 10^{-3}$. **d**) Field number and mean field area per cell after reapplying the occupancy mask following smoothing and using a minimum field area of 200 $cm^2$. Points show epoch means, lines connect paired epochs and diamonds show group means. Field number yielded $W = 2$ and $P = 7.32 \times 10^{-4}$, and mean field area yielded $W = 0$ and $P = 2.44 \times 10^{-4}$.

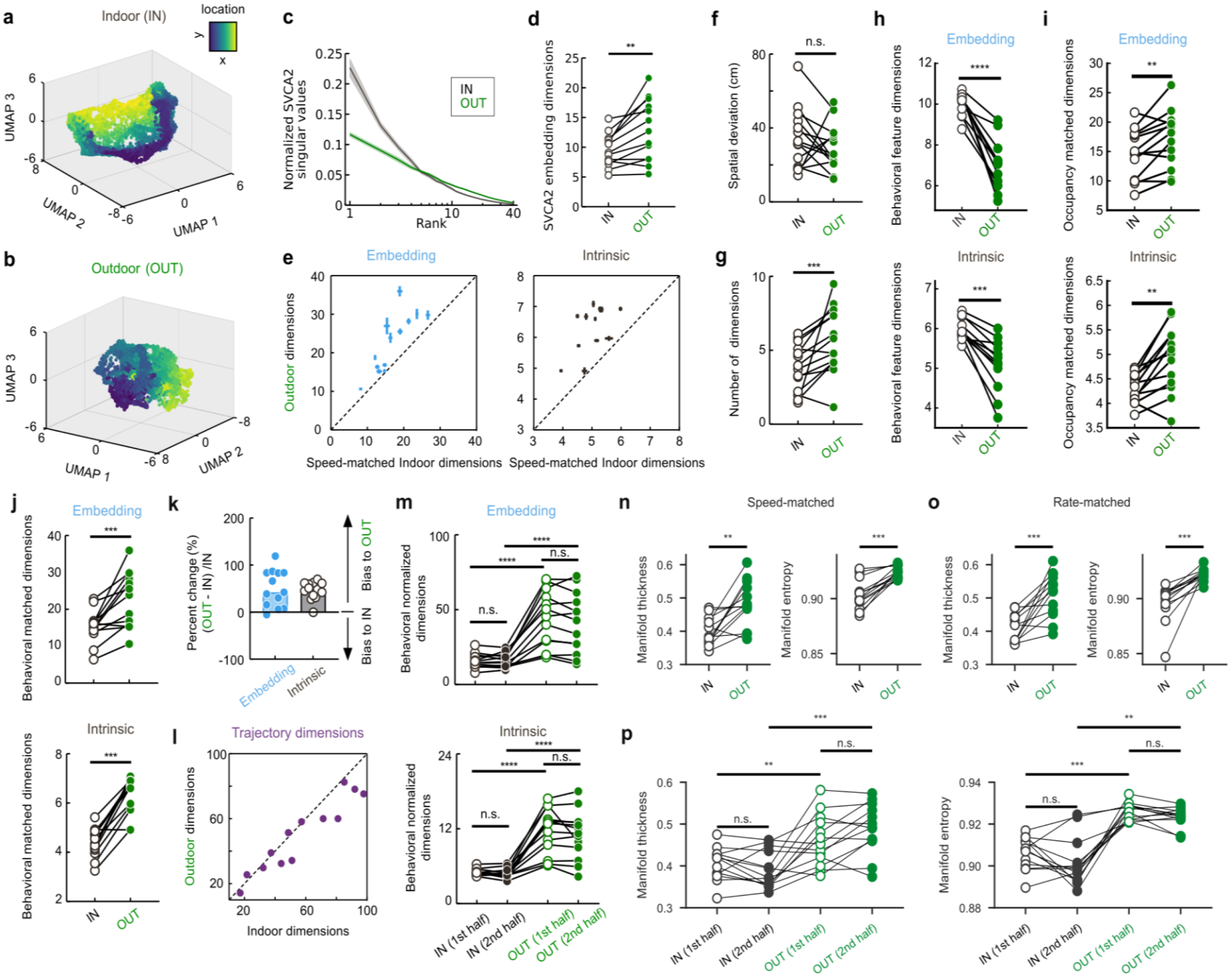


**Supplementary Fig. S6: Additional control analyses of hippocampal representational dimensionality in indoor and outdoor environments. a, b)** Uniform manifold approximation and projection (UMAP) embeddings of hippocampal neuronal population activity in indoor **(a)** and outdoor **(b)** paired sessions. Note that the indoor embedding exhibits a flattened, sheet-like structure organized by spatial position while outdoors it becomes more volumetric. **c)** Normalized singular-value spectra estimated using SVCA2 for indoor (grey) and outdoor (green) population activity (mean ± s.e.m). **d)** Participation ratio of the SVCA2 spectrum ($n = 13$ pairs from 5 rats, $**P = 0.0012$, paired Wilcoxon signed-rank test). **e)** Running speed-matched indoors versus outdoors dimensionality ($n = 13$ pairs from 5 rats). Data are presented as in Fig. 2g. **f)** Spatial deviations across repeated traversals of the same paths were matched between indoor and outdoor environments (n.s., $p = 0.19$, Wilcoxon paired test; $n = 13$ session pairs). **g)** Neural activity restricted to these repeated trajectories exhibited higher dimensionality outdoors than indoors ($***p = 0.00085$, Wilcoxon paired test; $n = 13$ session pairs). **h)** Participation ratio (top) and correlation dimension (bottom) of 21 behavioral features during movement (participation ratio, $****p = 5.04 \times 10^{-6}$; correlation dimension, $***p = 1.45 \times 10^{-4}$; two-sided paired t-tests; $n = 12$ recording-day pairs). **i)** Neural embedding (top) and intrinsic (bottom) dimensionality after matching spatial occupancy and dwell time between environments (embedding, $**p = 0.0081$; intrinsic, $**p = 0.0024$; two-sided Wilcoxon paired tests; $n = 13$ session pairs). **j)** Dimensionality after subsampling indoor neural states to match outdoor trajectory predictability (***both p’s = 0.0049, Wilcoxon paired test; $n = 13$ session pairs). **k)** Percentage of change in embedding (blue) and intrinsic (gray) dimensionality between indoor and outdoor conditions after the behavioral matching shown in **j** ($n = 13$ session pairs). **l)** Behavioral trajectory dimensionality (computed with PCA on heading direction values at each spatial location) over was higher outdoors than indoors ($*p = 0.033$, $n = 13$ session pairs).

### Supplementary Fig. S6 (continued)

**m)** Dimensionality did not differ significantly over time within either environment but remained higher outdoors than indoors (Embedding: n.s., p(OUT 1st vs. OUT 2nd) = 0.30, p(IN 1st vs. IN 2nd) = 0.98, ****p(OUT 1st vs. IN 1st) = 0.00015, ****p(OUT 2nd vs. IN 2nd) = 0.00082; Intrinsic: n.s., p(OUT 1st vs. OUT 2nd) = 0.51, p(IN 1st vs. IN 2nd) = 0.57, ****p(OUT 1st vs. IN 1st) = $7.75 \times 10^{-5}$, ****p(OUT 2nd vs. IN 2nd) = 0.00017; repeated-measures one-way ANOVA with Tukey’s post hoc test; n = 13 session pairs). **n)** Manifold thickness (left) and persistent entropy (right) after matching running-speed distributions (thickness, **p = 0.0017; entropy, ***p = $2.4 \times 10^{-4}$). **o)** As in **n**, after matching each neuron’s firing rate between environments by randomly removing spikes in the environment with the higher rate (thickness, ***p = $7.3 \times 10^{-4}$; entropy, ***p = $2.4 \times 10^{-4}$). **p)** Thickness (left) and entropy (right) computed separately for the first and second halves of each session (thickness: IN p = 0.19, OUT p = 0.080; entropy: IN p = 0.17, OUT p = 0.080). Both were higher outdoors in the first half (thickness, **p = 0.0061; entropy, ***p = $2.4 \times 10^{-4}$) and in the second half (thickness, ***p = $2.4 \times 10^{-4}$; entropy, **p = 0.0012). **n–p**, n = 13 session pairs from 5 rats; lines connect values from the same session.

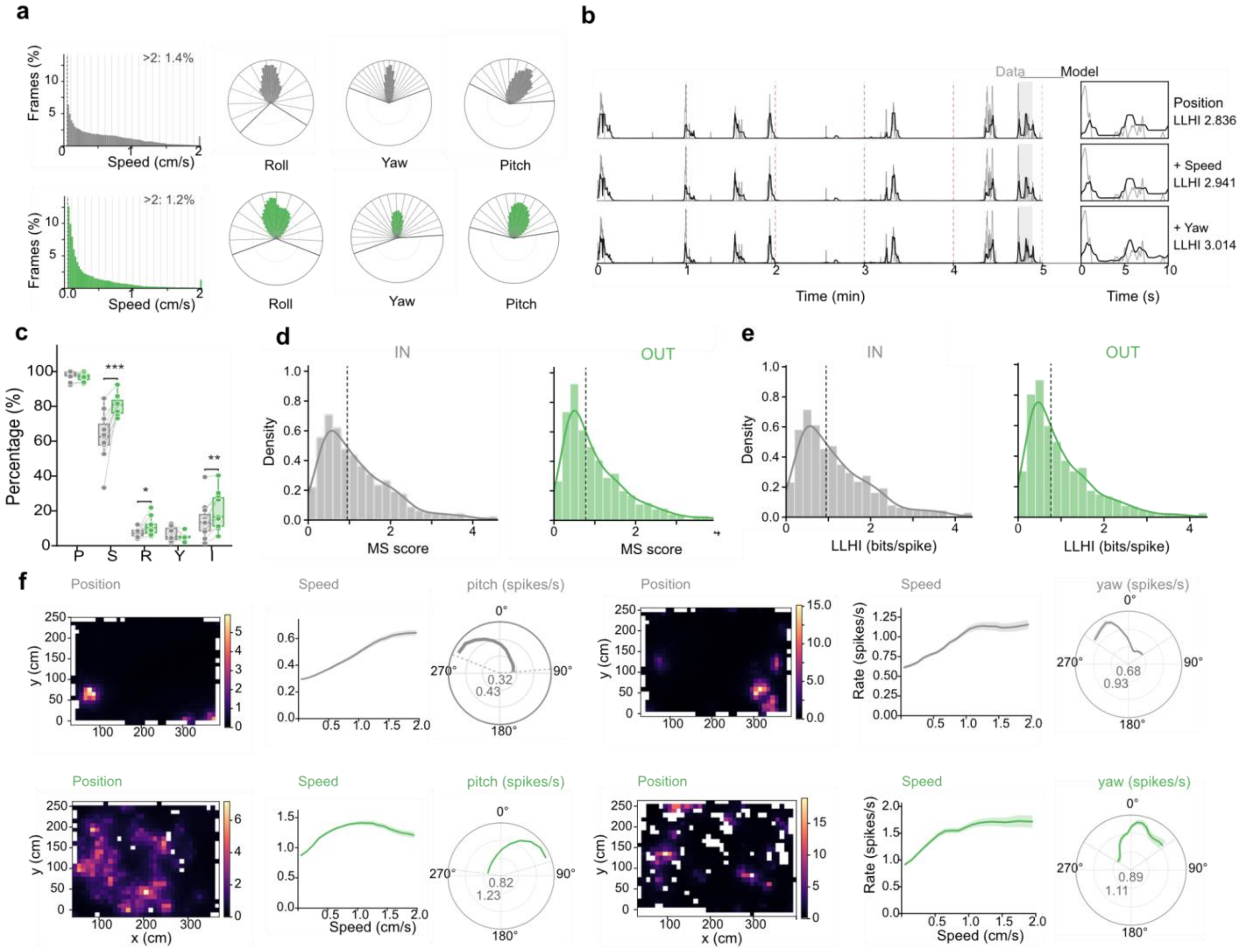


**Supplementary Fig. S7: GLM fitting and mixed selectivity in CA1 neurons.** **a)** Binning of behavioral variables used in the GLM. Distributions of running speed and head roll, pitch, and yaw are shown for indoor (gray, top) and outdoor (green, bottom) recordings. **b)** Representative observed and predicted firing activity as behavioral variables were sequentially added to the GLM. Models include position alone (top), position and speed (middle), and position, speed, and yaw (bottom). Gray traces show observed activity, and black traces show model predictions. Dashed lines mark corresponding time points across models; right panels show an expanded segment. Improvements in model fit were quantified by log-likelihood improvement relative to a constant-rate model (LLH; bits/spike). **c)** Percentage of neurons significantly tuned to position (P), speed (S), roll (R), head–body angle (Y), and pitch (I) in indoor and outdoor conditions ($n = 11$ paired sessions from 4 rats; P: $p = 0.208$; S: $p = 5.65 \times 10^{-4}$; R: $p = 0.049$; Y: $p = 0.222$; I: $p = 4.55 \times 10^{-3}$; paired t-tests).**d)** Distributions of mixed selectivity scores across neurons in indoor and outdoor recordings. **e)** Distributions of GLM prediction performance, quantified by LLHI relative to a constant-rate model (bits/spike). **f)** Representative spatial and behavioral tuning profiles derived from fitted GLM coefficients for four neurons, showing position, speed, and head pitch or yaw tuning.

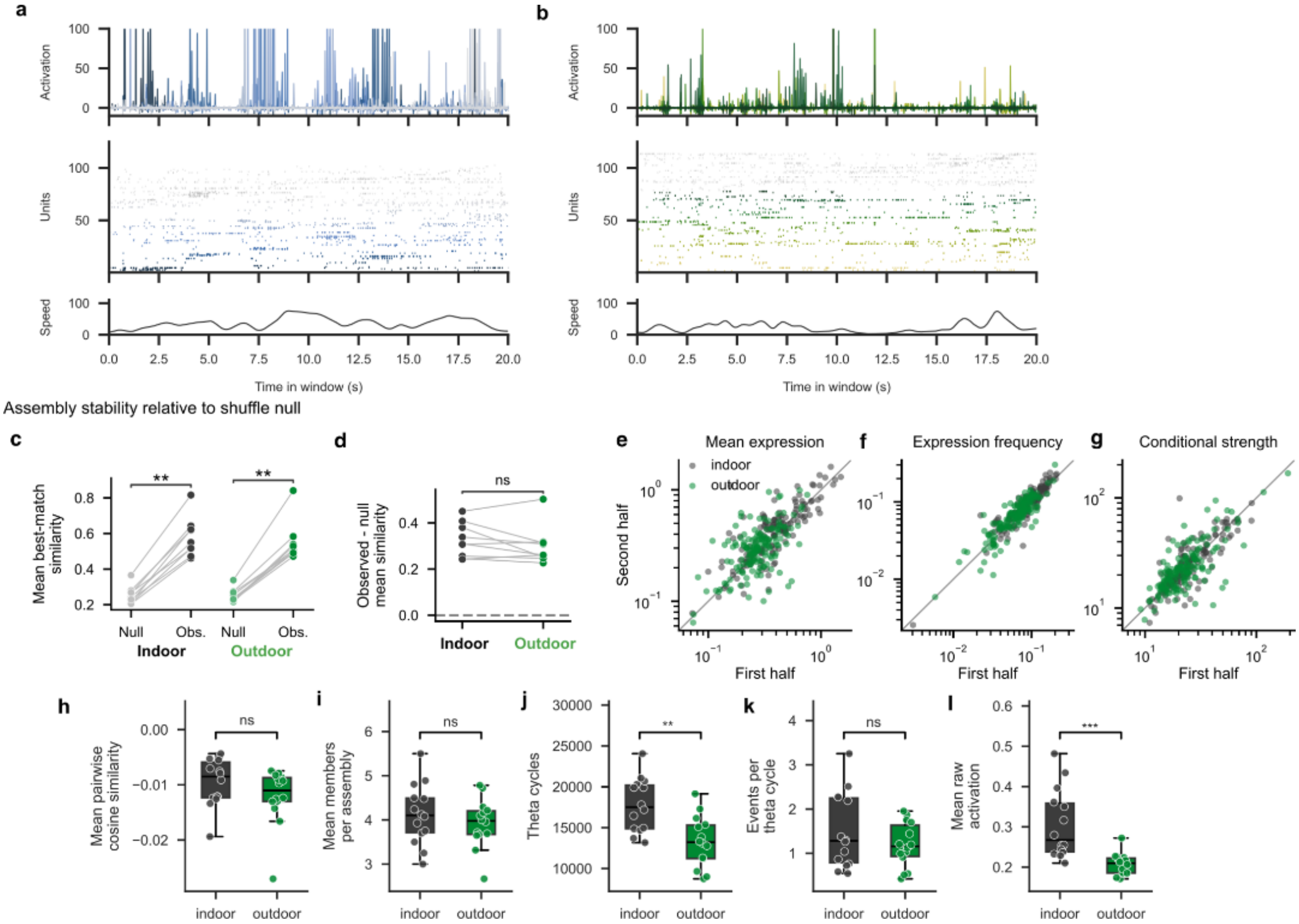


**Supplementary Fig. S8: Assembly stability and expression. a,b**) Example assembly activation traces, spike rasters and running speed during 20-s indoor (**a**) and outdoor (**b**) epochs from the same recording day in one rat. Raster colours indicate assembly membership. **c–l**, Analyses used 13 paired indoor–outdoor sessions from 5 rats. **c**) Mean split-half best-match similarity, measured as the maximum absolute cosine similarity between assembly weight vectors across halves, compared with shuffled ($n = 200$) neuron identities (one-sided Wilcoxon signed-rank tests, $W = 91$ and $P = 1.221 \times 10^{-4}$ in each environment). **d**) Observed mean best-match similarity minus the null mean, divided by the standard deviation across shuffles (two-sided paired Wilcoxon signed-rank test, $W = 27$, $P = 0.22$). **e–g**) First- versus second-half mean expression (**e**, a.u.), expression frequency (**f**, fraction of theta cycles) and conditional expression strength (**g**, a.u.). $N = 203$ indoor and 217 outdoor assemblies. Indoor and outdoor results, respectively, were **e**, $W = 16$ and 15, $P = 0.03979$ and 0.03271; **f**, $W = 12$ and 23, $P = 0.01709$ and 0.1272; and **g**, $W = 31$ and 34, $P = 0.3396$ and 0.4548. Two-sided Wilcoxon signed-rank tests. **h–l**) Mean pairwise cosine similarity of assembly weights (**h**), mean number of members per assembly (**i**), number of retained running theta cycles (**j**), assembly events per theta cycle (**k**) and mean raw activation (**l**). Each point represents one task epoch, and lines connect epochs from the same recording day. Two-sided paired Wilcoxon signed-rank tests gave **h**, $W = 25$, $P = 0.168$; **i**, $W = 45$, $P = 1.000$; **j**, $W = 15$, $P = 0.033$; **k**, $W = 19$, $P = 0.068$; and **l**, $W = 9$, $P = 0.0081$.

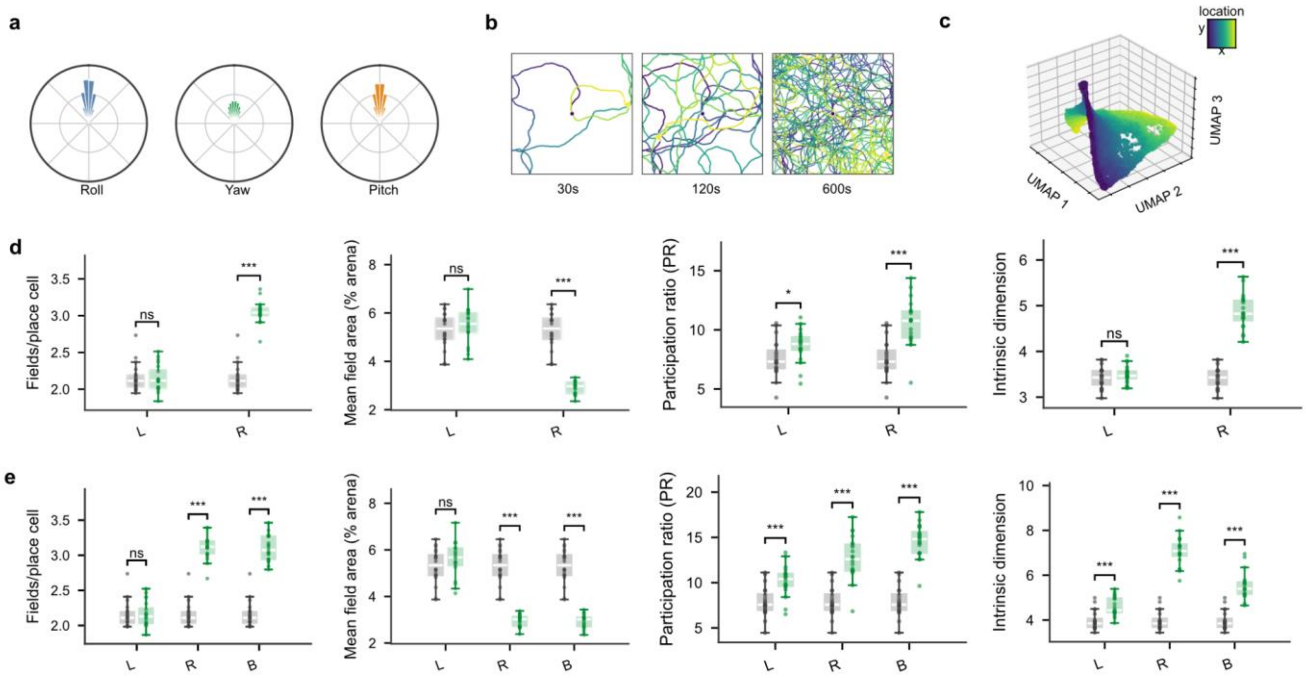


**Supplementary Fig. S9: Simulated behavior and parameter ablations. a)** Distributions of simulated head roll, yaw, and pitch during virtual exploration. **b)** Representative simulated trajectories over increasing durations (30, 120, and 600 s), colored by spatial location. **c)** Three-dimensional UMAP embedding of simulated population activity in stage 1 (S1; position-only inputs), colored by the animal's spatial location. **d)** Effects of spatial correlation length (L) and spatial input rank (R) on place-field properties and population dimensionality in S1. For each ablation, the corresponding outdoor parameter was matched to its paired indoor value, while the remaining parameters were unchanged. From left to right: mean number of fields per place cell (L: $p = 0.95$; R: $p = 2.82 \times 10^{-13}$), mean place-field area expressed as a percentage of the arena (L: $p = 0.23$; R: $p = 2.49 \times 10^{-11}$), participation ratio (PR; L: $p = 0.023$; R: $p = 5.21 \times 10^{-7}$), and intrinsic dimension (ID; L: $p = 0.079$; R: $p = 6.46 \times 10^{-12}$). **e)** Effects of spatial correlation length (L), spatial input rank (R), and behavioral input gain (B) on the same four metrics in stage 2 (S2; position and behavioral inputs). Each ablation matched one outdoor parameter to its paired indoor value while preserving the remaining parameters. From left to right: mean number of fields per place cell (L: $p = 0.77$; R: $p = 2.08 \times 10^{-13}$; B: $p = 4.9 \times 10^{-12}$), mean place-field area (L: $p = 0.084$; R: $p = 5.13 \times 10^{-11}$; B: $p = 3.77 \times 10^{-11}$), PR (L: $p = 9.05 \times 10^{-5}$; R: $p = 2.07 \times 10^{-9}$; B: $p = 4.19 \times 10^{-10}$), and ID (L: $p = 1.50 \times 10^{-4}$; R: $p = 2.56 \times 10^{-13}$; B: $p = 5.83 \times 10^{-8}$). In d and e, gray and green indicate indoor and outdoor conditions, respectively. Each point represents an independent model realization ($n = 20$ paired realizations). Statistical comparisons were performed between indoor and outdoor conditions within each ablation using two-sided paired t-tests ($df = 19$; uncorrected p values). Significance annotations required both $p < 0.05$ and a relative change of at least 5% compared with the indoor mean.
